# Postnatal nutrition shapes ovarian metabolism across generations and responses to neonatal leptin

**DOI:** 10.64898/2026.11.27.769694

**Authors:** Dominika Gutkowska-Kawka, Anna Ajduk, Mariola A. Dietrich, Maria M. Guzewska, Tomasz Molcan, Kamil Myszczynski, Marta Romaniewicz, Małgorzata Sikora, Anna-Katharina Hankele, Susanne E. Ulbrich, Monika M. Kaczmarek

## Abstract

Early-life nutritional programming shapes long-term reproductive health, with ovarian metabolism linking energy metabolism to endocrine regulation. Here, we show that maternal undernutrition during lactation alters the milk proteome, lowers milk leptin concentration, and persistently reshapes ovarian physiology in offspring. Impaired follicular development and altered steroidogenesis accompany changes in ovarian lipid and mitochondrial pathways, as well as oocyte bioenergetics. Parental nutritional history also shapes distinct ovarian and oocyte metabolic profiles in the subsequent generation, even as reproductive abnormalities become less pronounced. Neonatal leptin supplementation elicits distinct ovarian transcriptional responses depending on early nutritional history, implicating leptin availability in ovarian programming. Reciprocal cross-fostering identifies the postnatal maternal environment as a contributor to the intergenerational ovarian changes. Together, these findings identify lactation as a window during which maternal nutrition shapes ovarian and oocyte metabolism, with effects extending beyond one generation.

## Introduction

The tight coordination between energy metabolism and reproduction reflects an evolutionarily conserved adaptation that balances reproductive investment with energetic resources while ensuring the metabolic support required for successful reproduction [1, 2]. This bidirectional coordination is particularly critical in mammals, where the energetic demands of gestation and lactation require profound metabolic adjustments to sustain offspring development. Importantly, the foundations of this functional integration may be shaped during critical windows of early life, when nutritional and hormonal signals influence the development of mechanisms governing energy homeostasis and reproductive function [3, 4]. Nutritional conditions encountered during these sensitive periods may therefore leave a lasting imprint on female reproductive physiology, potentially altering its responsiveness to metabolic cues and reproductive capacity later in life [5, 6]. The implications may extend beyond the exposed female, as her metabolic and reproductive phenotype can subsequently shape the nutritional and hormonal environment experienced by her offspring during gestation and lactation [6, 7].

Maternal metabolic physiology may also influence the next generation through the oocyte itself. Within the ovarian follicle, intimate metabolic cooperation between the oocyte and its surrounding somatic cells supports the acquisition of developmental competence, with mitochondrial function playing a central role in this process [8, 9]. Disruption of this finely coordinated system may leave a lasting imprint on female reproductive capacity, while potentially altering the metabolic and molecular resources passed on to the developing embryo. Thus, early-life nutritional conditions may leave a reproductive legacy through two interconnected routes: the maternal environment supporting offspring development and the metabolic machinery inherited through the oocyte.

In rodents, lactation represents a particularly sensitive period of postnatal development, during which hypothalamic circuits regulating energy balance undergo substantial structural and functional maturation [10]. Throughout this period, maternal milk provides not only essential nutrients but also bioactive factors capable of influencing offspring physiology. Among these, leptin is of particular interest because of its dual role in metabolic homeostasis and reproductive regulation [11]. Its concentration in milk can vary with maternal nutritional and metabolic status [12,13] while experimental evidence indicates that orally supplied leptin can enter the neonatal circulation [14]. These properties make leptin a plausible mediator of maternal nutritional signals during a period when the physiological foundations of reproductive function are being established.

Here, using a mouse model of maternal undernutrition restricted to lactation, we investigated how alterations in the early postnatal nutritional and endocrine environment shape ovarian development, metabolic regulation, and reproductive function across generations. By integrating ovarian transcriptomics with analyses of follicular development, steroidogenesis, reproductive performance, and oocyte bioenergetics, we sought to determine whether early nutritional adversity leaves a lasting imprint on the ovarian environment and the metabolic state of the oocyte. We further examined how parental nutritional histories contribute to the reproductive and metabolic phenotypes of the subsequent generation. Motivated by lower milk leptin levels, we supplemented leptin during the neonatal surge to assess ovarian transcriptional responses in both nutritional groups (undernourished and control). Finally, reciprocal cross-fostering was used to assess the contribution of the postnatal maternal environment to the intergenerational consequences of early nutritional perturbation in mothers.

## Results

### Maternal undernutrition during lactation remodels the early postnatal signaling environment

To determine how maternal undernutrition modifies the lactational environment encountered by developing female offspring, we assessed milk availability and protein composition in nutritionally restricted F0 dams and their adult F1 daughters fed *at libitum* at lactation day 9 (Figure 1 A). Lactational undernutrition reduced milk yield in F0 dams, whereas milk production was preserved in F1 females (Figure 1B). Despite these differences in milk availability, total milk protein concentrations remained unchanged in F0 and F1 dams (Figure 1C). Proteomic profiling, however, revealed selective, generation-specific alternations in milk protein composition (Figure 1D, Figure S1A-E; Table S1). In F0 LUN dams, the relative abundance of α-S1-casein (CSN1S1) and β-casein (CSN2) was increased, whereas transferrin (TRF), whey acidic protein (WAP), α-lactalbumin (LALBA), carboxyl ester lipase (CEL), and albumin (ALB) were reduced. Notably, proteins belonging to the α-S2-casein family displayed divergent patterns, with most CSN1S2A-associated spots showing reduced abundance, whereas CSN1S2B-associated spots consistently increased. β2-Microglobulin (B2M) was also increased (Figures 1D and S1E; Table S1). Notably, despite unrestricted food availability and preserved milk production, adult F1 LUN females exhibited alterations in milk protein composition (Figure 1D and S1A-D; Table S1). These changes included increased relative abundance of CSN1S1, TRF, quiescin sulfhydryl oxidase 1 (QSOX1), kininogen 1 (KNG1), α2-HS-glycoprotein (AHSG), and immunoglobulin heavy constant α (IGHA), alongside reduced abundance of CSN2 and hemoglobin subunit β-1 (HBB-B1). Of particular note, TRF displayed opposite abundance in milk between generations, decreasing in F0 LUN but increasing in F1 LUN dams. Integration of milk protein composition with a reference mammary transcriptomic dataset (GSE60450) [15] placed the proteins altered in milk within the broader transcriptional landscape of lactating mammary epithelium, including milk-secretory, metabolic, and immune-related components (Figure 1E). Notably, genes encoding these proteins were enriched among the top 1% most highly expressed genes in the lactating mammary gland, particularly in the F0 group (Figure S1D). Together, these findings suggest that undernutrition during lactation not only alters the abundance of major milk proteins in F0 dams but has lasting intergenerational effects in F1 daughters fed *ad libitum* during their own lactation.

**Fig. 1.**
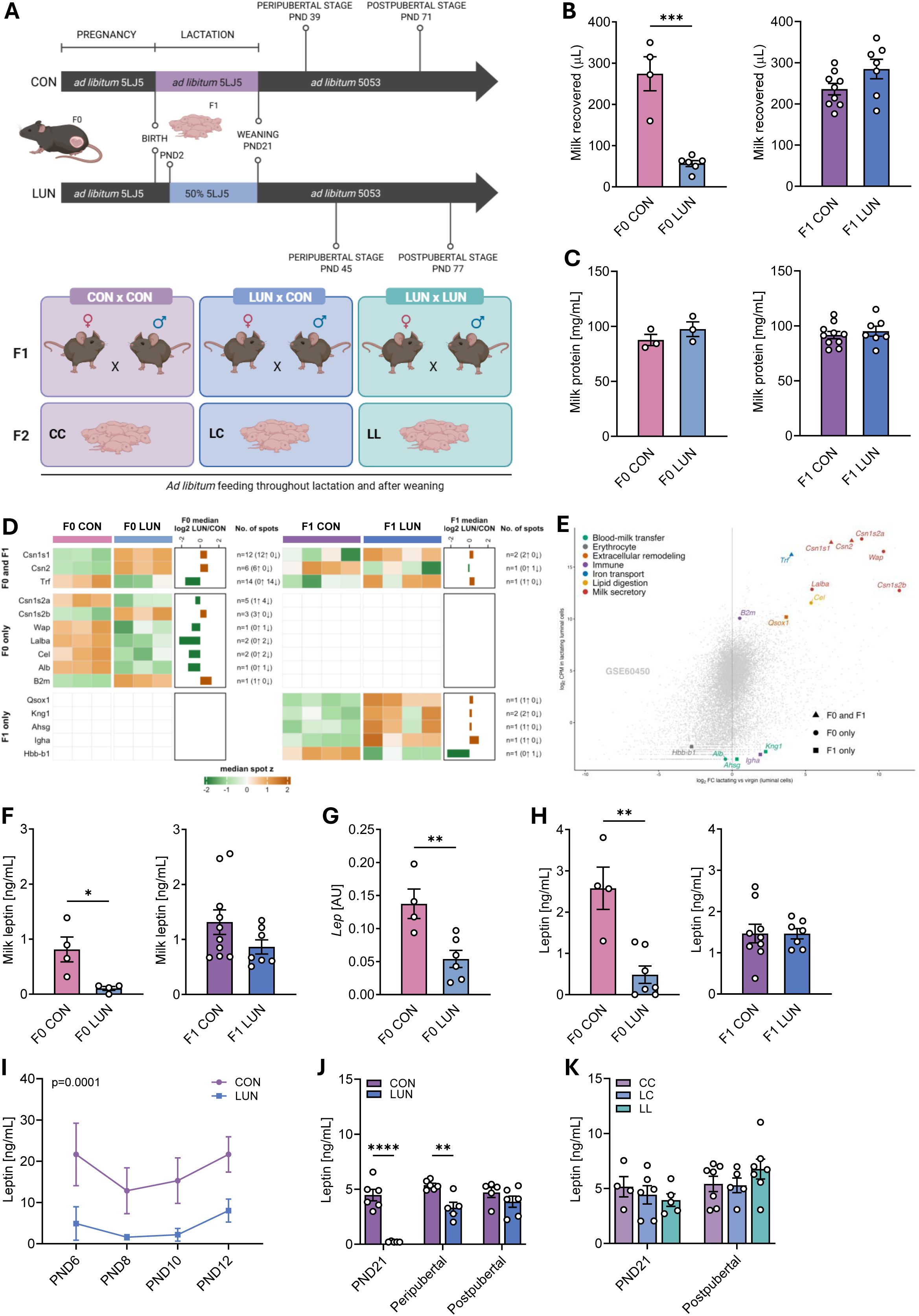
Maternal undernutrition remodels the early postnatal signaling environment by altering milk bioactive composition and neonatal leptin exposure. (A) Experimental design of the maternal undernutrition during lactation (LUN) model (upper panel) and subsequent breeding strategy used to generate F2 offspring (lower panel). (B) Milk recovered in F0 and F1 dams on lactation day 9 (F0, n = 4-6/group; F1, n = 7-9/group). (C) Total milk protein concentration in F0 and F1 dams at lactation day 9 (F0, n = 3/group; F1, n = 7-10/group). (D) Differentially abundant protein spots identified in milk samples of F0 and F1 dams at lactation day 9 (F0, n = 3/group; F1, n = 4/group). (E) Differentially abundant milk proteins mapped to corresponding transcripts in a reference RNA-seq dataset for lactating mouse mammary glandular epithelium (GSE60450, Fu et al., 2015). (F) Milk leptin concentration in F0 and F1 dams at lactation day 9 (F0, n = 4/group; F1, n = 7-10/group). (G) Mammary gland leptin gene expression in F0 dams at lactation day 9 (n = 4-6/group). (H) Maternal plasma leptin concentration in F0 and F1 dams at lactation day 9 (F0, n = 4-7/group; F1, n = 7-9/group). (I) Plasma leptin concentration in F1 offspring during the early postnatal period from PND6 to PND12 (n = 3-5/group/timepoint). (J) Plasma leptin concentration at PND21, the peri- and postpubertal stages in F1 female offspring (n = 5-6/group/timepoint). (K) Plasma leptin concentration at PND21 and the postpubertal period in F2 female offspring (n = 4-9/group/timepoint). Statistical significance was determined using Student’s t-test (B, C, F-H) or two-way ANOVA followed by Šídak’s post hoc test (I, J, K). Data are presented as mean ± SEM. *p < 0.05, **p < 0.01, ***p < 0.001, ****p < 0.0001.

We next investigated whether maternal undernutrition also affects leptin, a key bioactive signal linking maternal metabolic status to offspring development, across both generations. At lactation day 9, F0 LUN dams exhibited reduced milk and circulating leptin levels, along with decreased mammary gland *Lep* expression (Figures 1F-H). Consistent with these changes, F1 female offspring exposed to maternal undernutrition during lactation exhibited reduced circulating leptin concentrations from PND6 to PND12 (Figure 1I), with lower levels also observed at PND21 and around puberty (Figure 1J). It was accompanied by reduced *Lep* expression in gonadal fat of peripubertal F1 LUN females (Figure S1F). In contrast, milk and circulating leptin concentrations did not differ between adult F1 CON and F1 LUN dams during their own lactation (Figure 1F and 1H). Interestingly, their daughters, LC and LL F2 females, showed unchanged circulating leptin levels at PND21 and as adults (Figure 1K), while gonadal fat *Lep* expression was decreased but only in LL females at PND21 (Figure S1G). These results indicated that circulating, milk, and tissue specific leptin levels are affected by maternal undernutrition in F1 generation, which is gradually diluted with puberty attainment and in F2 generation. Collectively, maternal nutrition derived changes in milk composition are shaping the developmental signaling environment of offspring across generations.

### Maternal undernutrition during lactation alters body composition and reproductive traits, with more limited effects in the next generation

The long-term consequences of altered lactational environment were subsequently evaluated by examination of female offspring growth trajectories and body composition. F1 LUN females exhibited reduced body weight at weaning (PND21), a difference that persisted across subsequent stages of reproductive maturation (Figure 2A) and adulthood (Figure S2A). This sustained growth trajectories were accompanied by alterations in body composition, including decreased adipose tissue at weaning and during the peripubertal period (Figure 2A and Figure S2C), whereas lean mass remained reduced up to postpubertal stage(Figure S2C).

**Fig. 2.**
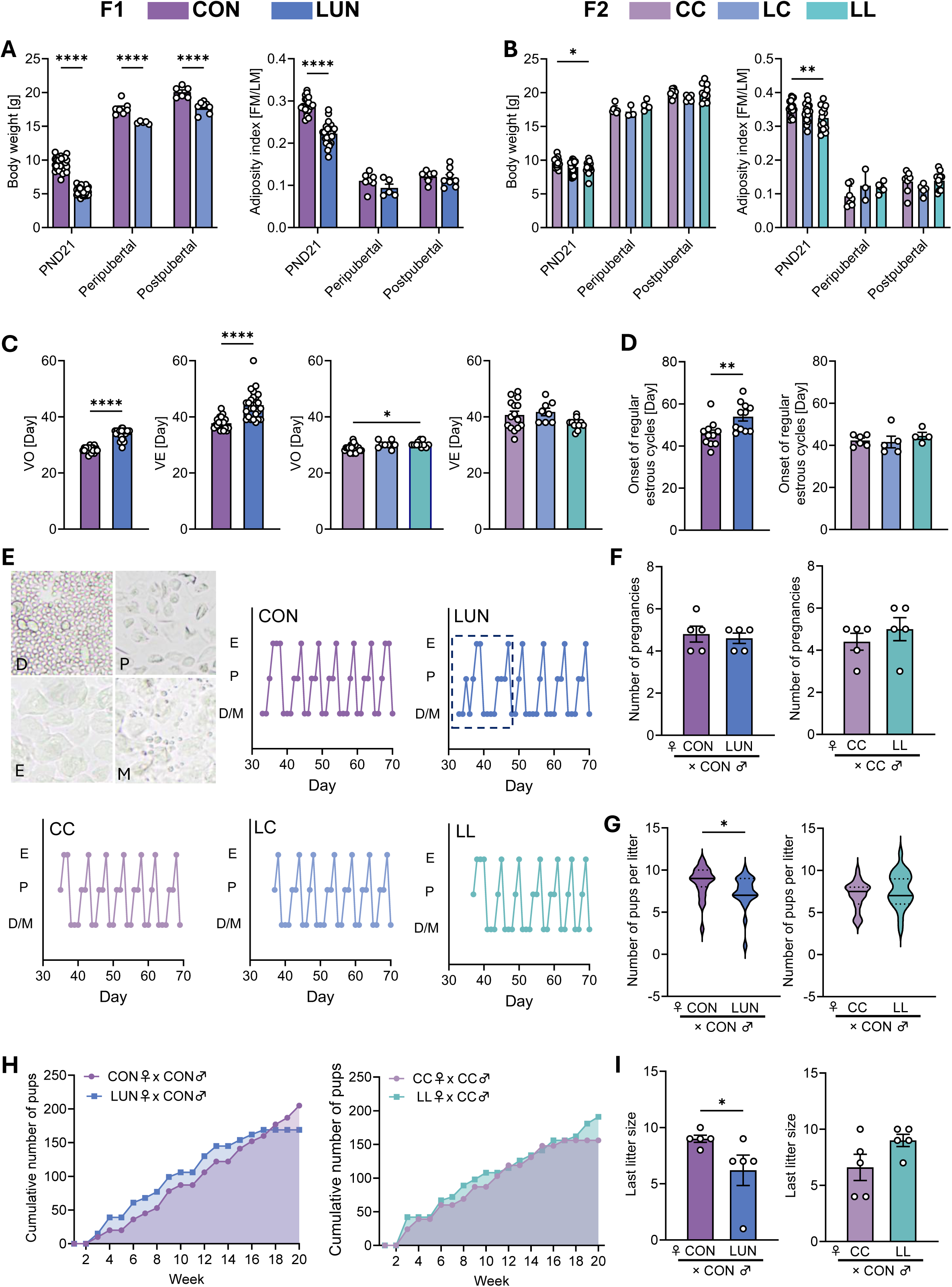
Early postnatal remodeling of the milk environment programs long-term changes in body composition and reproductive capacity. (A) BW and adiposity changes on PND21 (weaning), at the peripubertal stage, and upon attainment of full reproductive maturity in F1 offspring. BW at the latter two developmental stages was measured during *diestrus* (body weight: PND21, n = 35-44/group; peripubertal, n = 5-7/group; postpubertal n = 6-9/group; adiposity: PND21, n = 21-27/group; peripubertal, n = 5-6/group; postpubertal n = 6-8). (B) BW and adiposity changes on PND21 (weaning), at the peripubertal stage, and upon attainment of full reproductive maturity in F2 offspring (body weight and adiposity: PND21, n = 15-17/group; peripubertal, n = 3-7/group; postpubertal n = 5-10/group). (C) Timing of puberty in F1 and F2 female offspring. VO, vaginal opening; VE, vaginal estrus (F1, n = 20-24/group; F2, n = 8-18/group). (D) Age at established regular estrous cycles in F1 and F2 female offspring (F1, n = 11/group; F2 n = 4-6/group). (E) Representative estrous cyclicity of F1 and F2 females. D/M, *diestrus*/*metestrus*; P, *proestrus*; E, *estrus*. (F) Number of pregnancies in F1 and F2 females during the 20-week breeding period (n=5/group). (G) Number of pups per litter in F1 and F2 females (n = 5/group). (H) Cumulative number of offspring over the 20-week breeding period in F1 and F2 females (n = 5/group). (I) Litter size in the final pregnancy of F1 and F2 females (n = 5/group). Data are presented as mean ± SEM for bar graphs and as violin plots with horizontal lines indicating the median. Statistical significance was assessed using two-way ANOVA followed by Šídák’s (A) or Dunnett’s (B) multiple-comparisons test; Student’s t-test (C and D; F1) or one-way ANOVA followed by Dunnett’s multiple-comparisons test (C and D; F2); and the Mann–Whitney U test (F, G, and I). *p < 0.05, **p < 0.01, ****p < 0.0001.

To determine whether these somatic alterations were also evident in the subsequent generation, we examined growth and body composition in F2 offspring, which was not directly exposed to nutritional insult. Unlike the persistent phenotype observed in directly exposed F1 females, F2 LL female offspring showed transient reduction in body weight and adipose tissue at PND21 (Figure 2B, Figure S2B and Figure S2D). However, a residual reduction in lean mass emerged at the postpubertal stage only in F2 LL females (Figure S2D). These results indicated that growth phenotype associated with direct lactational exposure are attenuated in the next generation sired by both undernourished parents, albeit with a generally gradual weakening trend.

Next, we investigated whether changes in somatic development were accompanied by alterations in puberty attainment and reproductive performance. F1 LUN females exhibited a marked delay in pubertal onset, whereas delayed puberty signs in F2 generation were restricted only to delayed vaginal opening in LL females (Figure 2C and Figure S2E). In addition, F1 LUN females showed prolonged phase of the estrous cycle irregularity, despite unchanged overall cycle length and duration of each an individual cycle phase, while F2 females (LC and LL) progressed through puberty without any alternations in the estrous cycle (Figure 2D and Figure 2E; Figure S2F and Figure S2G). Importantly, altered progression through puberty in F1 LUN further affected reproductive output. Although the number of pregnancies, latency to first pregnancy, and intervals between successive pregnancies were comparable to controls (Figure 2F; Figure S2H–J), F1 LUN females produced fewer pups per litter (Figure 2G). This reduction was particularly evident toward the end of the 20-week-long reproductive performance assessment window (Figure 2H) and in the final pregnancy assessed (Figure 2I). Despite smaller litters, the cumulative number of offspring per F1 LUN dam did not differ from controls (Figure S2H–J). In addition, the reproductive performance measures did not differ in F2 females (Figure 2G–I; Figure S2H–J). Together, these findings reveal that maternal lactational undernutrition leaves a lasting imprint on somatic development and progression through puberty, with pronounced consequences in directly exposed females, with a substantially attenuated but still detectable phenotype in the subsequent generation.

### Early-life undernutrition alters ovarian function and metabolic gene expression across generations

To characterize the ovarian changes underlying the reproductive phenotype observed in LUN females, we assessed follicular development, ovarian steroidogenesis, and ovulatory capacity of F1 and F2 females. F1 LUN females exhibited reduced ovarian size, as indicated by a smaller mean ovarian cross-sectional area (Figure S3A), accompanied by pronounced alterations in follicular development. F1 LUN ovaries showed fewer secondary follicles at postpubertal females, while antral/preovulatory follicle numbers were consistently reduced across subsequent stages of reproductive development (Figure 3A). In contrast, early antral follicle numbers remained unchanged (Figure S3B). These alterations were not recapitulated in LL females (Figure 3B; Figure S3A and Figure S3C).

**Fig. 3.**
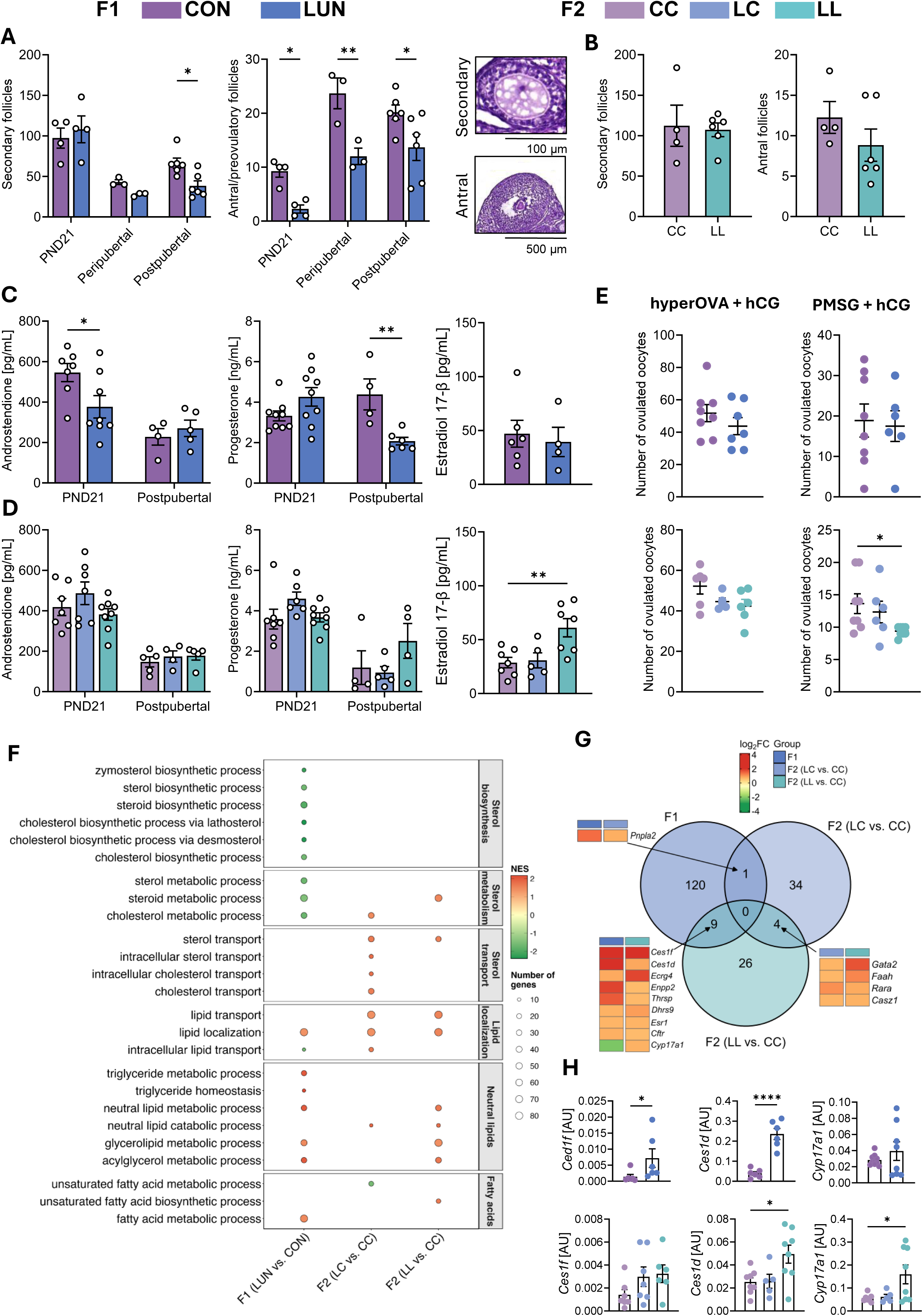
Early postnatal programming induces persistent structural, endocrine and metabolic remodeling of the ovary in F1 and F2 female offspring. (A) Number of secondary and antral/preovulatory follicles on PND21 (weaning), at the peri-pubertal stage, and upon attainment of full reproductive maturity in F1 female offspring (PND21, n = 4/group; peripubertal, n = 3/group; postpubertal n = 6). (B) Number of secondary and antral/preovulatory follicles on PND21 (weaning) in F2 female offspring (n = 4-6/group). (C) Circulating levels of ovarian steroid hormone profile on PND21 (weaning) and upon attainment of full reproductive maturity in F1 female offspring (androstendione: PND21, n = 7-8/group; postpubertal n = 4-5/group; progesterone: PND21, n = 9/group; postpubertal n = 4-6; estradiol 17-β, PND21, n = 4-6 independent pools/group). (D) Circulating levels of ovarian steroid hormone profile on PND21 (weaning) and upon attainment of full reproductive maturity in F2 female offspring (androstendione: PND21, n = 7-8/group; postpubertal n = 4-5/group; progesterone: PND21, n = 6-8/group; postpubertal n = 4-5; estradiol 17-β, PND21, n = 5-7/group). (E) Ovulatory response to hormonal stimulation in F1 and F2 female offspring (F1: hyperOVA + hCG, n = 7-8/group; PMSG + hCG, n = 6-8/group; F2: hyperOVA + hCG, n = 5-6/group; PMSG + hCG, n = 6-8/group). (F) GSEA of selected GO terms related to lipid and sterol metabolism in F1 (LUN vs. CON) and F2 (LC vs. CC; LL vs. CC; adjusted P < 0.05). Dot size indicates gene count, and color represents normalized enrichment score (NES; red, positive; green, negative; F1: n = 6/group; F2: n = 4-5/group). (G) Venn diagram showing the overlap of lipid and sterol metabolism-related differentially expressed genes (DEGs; adjusted P < 0.05, |fold change| ≥ 1.5) between F1 (LUN vs. CON) and F2 (LC vs. CC and LL vs. CC) females. Heatmaps display log₂ fold changes of shared DEGs across the indicated comparisons (F1: n = 6/group; F2: n = 4-5/group). (H) RT-qPCR validation of selected lipid and sterol metabolism-related DEGs in F1 and F2 female offspring. (F1, n = 6-10/group; F2, n = 6-8/group). Data are presented as mean ± SEM. Statistical significance was assessed using two-way ANOVA followed by Tukey’s multiple-comparisons test (A); the Mann–Whitney U test (B, C, and D for estradiol); two-way ANOVA followed by Šídák’s multiple-comparisons test (C and D for androstenedione and progesterone); Student’s t-test (E, F1) or the Kruskal–Wallis test followed by Dunn’s multiple-comparisons test (E, F2); and Student’s t-test or the Mann–Whitney U test (H), depending on data distribution. *p < 0.05, **p < 0.01, ****p < 0.0001.

The structural ovarian phenotype in LUN females was accompanied by stage-specific alterations in steroid hormone levels. At weaning, circulation androstenedione levels were reduced, whereas estradiol-17β levels remained unchanged (Figure 3C). F1 LUN postpubertal females exhibited lower progesterone levels than controls (Figure 3C). Interestingly, F2 females showed increased estradiol-17β levels at weaning only when both parents had history of postnatal undernutrition (LL; Figure 3D). Notably, despite the absence of visible abnormalities in follicular development, F2 LL females exhibited a reduced ovulatory response to hormonal stimulation with PMSG and hCG protocol (Figure 3E), unmasking possible functional deficit in ovarian responsiveness.

We further investigated molecular changes associated with ovarian development in F1 and F2 generations (Figures S3D). Transcriptomic profiling of ovaries at PND21 revealed 788 differentially expressed genes (DEGs) in F1 LUN females (619 upregulated and 169 downregulated), compared with 244 in F2 LC females (239 upregulated and 5 downregulated) and 336 in F2 LL females (321 upregulated and 15 downregulated; Figures S3E and S3F). Greater overlap between F1 LUN and F2 LL ovaries than between F1 LUN and F2 LC ovaries was indicated (74 vs. 6 genes, respectively; Figure S3E).

GSEA showed coordinated alterations in ovarian metabolic pathways, with both generation-specific and shared transcriptional features. F1 LUN ovaries exhibited negative enrichment of cholesterol and sterol biosynthesis, mitochondrial organization, respiratory electron transport, and ATP synthesis-related pathways, accompanied by positive enrichment of pathways involved in lipid metabolism and intracellular lipid localization (Figures 3F and S4A). Consistent with these alterations, changes in genes involved in lipid and sterol metabolism, including *Dhcr24*, *Star*, *Hsd3b1* and *Cyp11a1*, alongside with altered genes associated with follicular development and ovarian function (Figures S4B and S4C). Notably, the negative enrichment of mitochondrial organization and respiration-related pathways observed in F1 LUN ovaries persisted in the F2 generation. Parental nutritional history specific metabolic responses were also indicated, including positive enrichment of glycolytic, pyruvate metabolic, and glucose-responsive pathways for LC ovaries, whereas lipid transport, glycerolipid metabolism, and fatty acid metabolism-related pathways were indicated for LL ovaries (Figure 3F and Figure S4A).

To build on these observations, we compared DEGs involved in lipid and sterol metabolism to identify shared transcriptional alterations across generations. This analysis identified 9 overlapping genes between F1 LUN and F2 LL ovaries, but only 1 between F1 LUN and F2 LC ovaries (Figure 3G and Figure 3H), supporting the recurrence of selected lipid- and steroid-related transcriptional alterations across generations and pointing at *Ces1d*, *Ces1f* and *Cyp17a1* as potent acting molecules.

Together, these findings reveal that early-life undernutrition is associated with lasting alterations in ovarian gene expression, with both shared and distinct transcriptional signatures across generations strictly depending on the parental nutritional history.

### Early-life undernutrition reshapes oocyte lipid organization and bioenergetics across generations

The consequences of ovarian metabolic remodeling may extend to the oocyte itself, potentially affecting its metabolic state. We therefore investigated whether early-life nutritional adversity, accompanied by profound alterations in the ovarian transcriptomic landscape and hormonal homeostasis, also translates into changes in oocyte mitochondrial function and bioenergetic competence.

We first characterized the basal metabolic state of metaphase II (MII) oocytes by assessing lipid storage, mitochondrial activity, and redox status (Figure 4A, Figure 4B, and Figure S5A). Interestingly, increased neutral lipid content in F1 LUN oocytes (Figure 4C) was accompanied by a greater number of lipid droplets (Figure 4D) of smaller mean size (Figure 4E). Consistent with this shift in lipid droplet architecture, the distribution of lipid droplets across size quartiles shifted toward smaller droplets (Figure 4F), while total lipid droplet area remained unchanged (Figure S5B). Increased content of neutral lipids was evident also in F2 oocytes in both LC and LL groups (Figure 4C). However, increase in the number of smaller lipid droplets was specifically seen in F2 LL oocytes (Figure 4F). Thus, early nutritional perturbation altered oocyte lipid organization across generations, with the most pronounced remodeling of lipid droplet architecture in F1 LUN and F2 LL offspring.

**Fig. 4.**
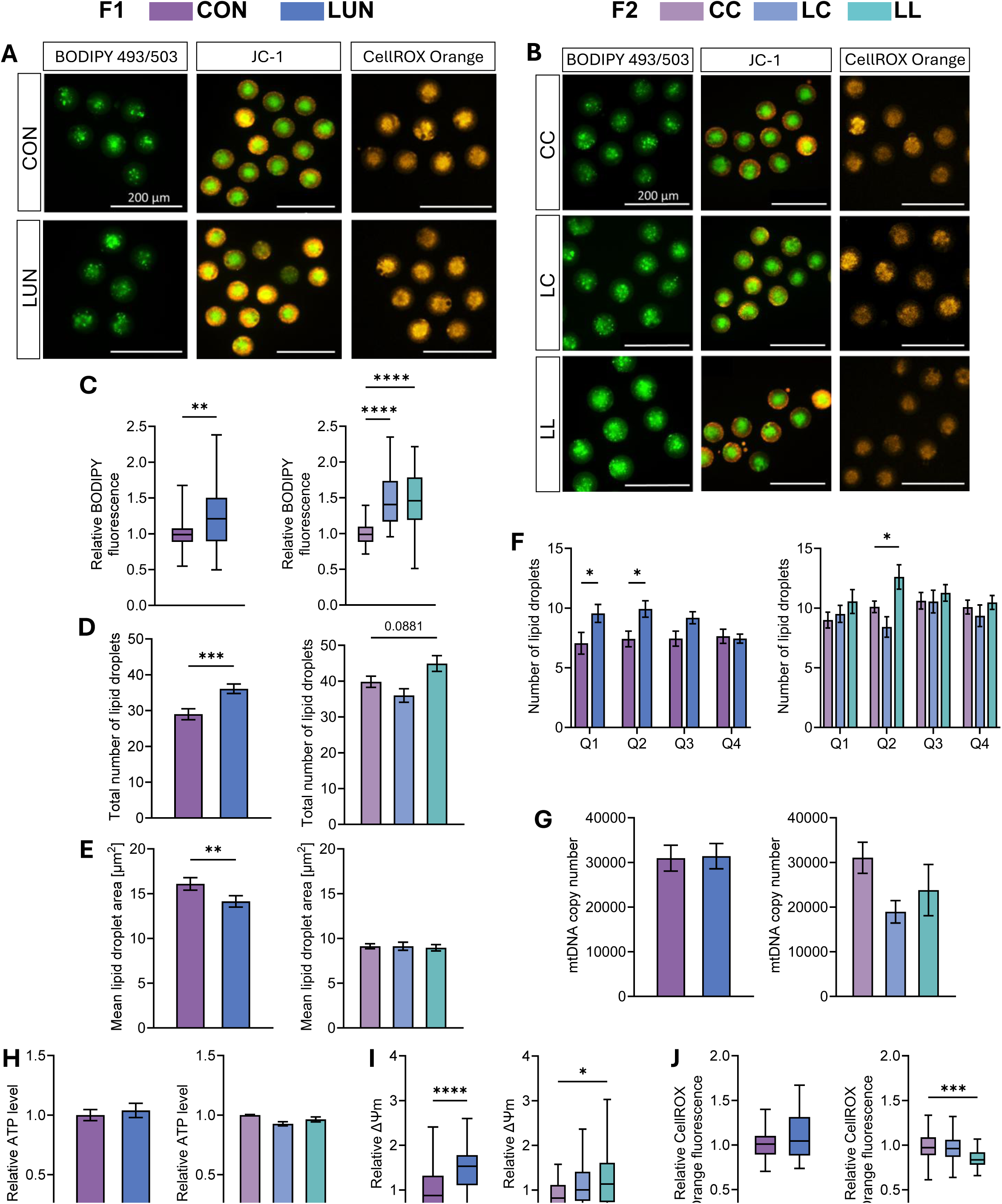
Early postnatal programming persistently modifies oocyte metabolic fitness. (A) Representative images of F1 MII oocytes stained with BODIPY, JC-1, and CellROX fluorescent probes. (B) Representative images of F2 MII oocytes stained with BODIPY, JC-1, and CellROX fluorescent probes. (C) Immunofluorescence for BODIPY in metaphase II (MII) oocytes from in F1 and F2 female offspring. (F1: n = 47-54 oocytes/group; n = 5-7 mice/group; F2: n = 36-48 oocytes/group; n = 5-8 mice/group). (D) Total number of lipid droplets in MII oocytes from F1 and F2 female offspring (F1: n = 35-54 oocytes/group; 5-6 mice/group; F2: 36-47 oocytes/group; 5-8 mice/group). (E) Mean lipid droplet area in MII oocytes from F1 and F2 female offspring (F1: n=35-54 oocytes/group; 5-6 mice/group; F2: . (F) Number of lipid droplets by size quartiles (Q1–Q4) in MII oocytes from F1 and F2 female offspring. Quartiles were defined based on the CON (F1) or CC (F2) group. (G) mtDNA copy number in MII oocytes from F1 and F2 female offspring (F1: n=10-15 oocytes/group; 5-6 mice/group;. (F1: n = 10-15 oocytes/group; n = 6-8 mice/group; F2: n = 3-4 oocytes/group; n = 3-4 mice/group). (H) ATP content in MII oocytes from F1 and F2 female offspring. (I) Mitochondrial membrane potential (ΔΨm) in MII oocytes from F1 and F2 female offspring (F1: n = 33-44 oocytes/group; n = 3-5 mice/group; F2: n = 32-46 oocytes/group; n = 6-8 mice/group). (J) Intracellular ROS levels in MII oocytes from F1 and F2 female offspring (F1: n = 44-45 oocytes/group; 4-6 mice/group; F2: n = 28-34 oocytes/group; n = 5-6 mice/group). (K) NAD(P)H autofluorescence in MII oocytes from F1 and F2 female offspring (F1: n = 126-148 oocytes/group; 9 mice/group; F2: n = 64-82 oocytes/group; 5-7 mice/group). (L) FAD autofluorescence in MII oocytes from F1 and F2 female offspring NAD(P)H autofluorescence in MII oocytes from F1 and F2 female offspring (F1: n = 126-148 oocytes/group; 9 mice/group; F2: n = 64-82 oocytes/group; 5-7 mice/group). (M) Optical redox ratio (ORR) in MII oocytes from F1 and F2 female offspring NAD(P)H autofluorescence in MII oocytes from F1 and F2 female offspring (F1: n = 126-148 oocytes/group; 9 mice/group; F2: n = 64-82 oocytes/group; 5-7 mice/group). Data are presented as mean ± SEM, except for box-and-whisker plots, which show the median (center line), interquartile range (box), and minimum and maximum values (whiskers). Statistical significance was assessed using the Mann–Whitney U test, one-way ANOVA followed by Dunnett’s multiple-comparisons test, or the Kruskal–Wallis test followed by Dunn’s multiple-comparisons test (C, D, E, G–M); and two-way ANOVA followed by Šídák’s multiple-comparisons test (F). *p < 0.05, **p < 0.01, ***p < 0.001, ****p < 0.0001.

Mitochondrial DNA (mtDNA) copy number remained unchanged across groups (Figure 4G), suggesting no major differences in mitochondrial content. Similarly, ATP levels did not differ between groups (Figure 4H). On the other hand, mitochondrial membrane potential (MMP) was increased in both F1 LUN and F2 LL oocytes (Figure 4I), but with reduced ROS levels only in F2 LL oocytes (Figure 4J).

To further resolve the metabolic state of the oocytes with mitochondrial alterations, we measured NAD(P)H and FAD autofluorescence (Figure 4K and Figure 4L); while individual signals remained unchanged, the optical redox ratio (ORR) was elevated in F1 LUN oocytes (Figure 4M), consistent with the increased MMP. In F2 oocytes, both NAD(P)H and FAD autofluorescence were reduced in LL group (Figure 4K and Figure 4L), while ORR remained elevated (Figure 4M), revealing a distinct bioenergetic signatures in the F2 generation. Importantly, these metabolic differences extended beyond the basal state. Time-resolved, non-invasive monitoring of NAD(P)H and FAD autofluorescence revealed altered redox dynamics in F1 LUN oocytes (Figure S5C). Moreover, the ORR was blunted at lower but enhanced at higher pyruvate concentrations in F1 LUN oocytes (Figure S5D). Redox dynamic was also changed in F2 generation, as both LC and LL oocytes exhibited greater declines in NAD(P)H and FAD autofluorescence, accompanied by time- and pyruvate-dependent shifts in redox balance (Figure S5C and Figure S5D). Together, these findings indicate that early nutritional programming persistently reshapes oocyte bioenergetic state and metabolic responsiveness, with distinct signatures emerging across generations.

Given the central role of oocyte metabolism in supporting meiotic progression and early embryogenesis [8,16], we next asked whether the bioenergetic remodeling observed in F1 LUN oocytes translated into altered meiotic integrity or developmental competence. Despite the changed metabolic phenotype, F1 LUN oocytes showed no overt abnormalities in meiotic spindle organization (Figure S5E) and preimplantation development (Figure S5F), with no differences in trophectoderm and epiblast markers at the blastocyst stage (Figure S5G). Together, above data suggest that altered metabolic dynamics and substrate utilization may enable oocytes to accommodate early nutritional perturbation while preserving their reproductive potential.

### Ovarian transcriptional responses to neonatal leptin are depend on early-life nutritional context

The neonatal leptin surge has been described in mice [17] and is present in control offspring but absent in offspring exposed to maternal undernutrition during lactation in the LUN model [18]. To test whether providing leptin during the expected surge window alters the ovarian transcriptome, F1 LUN females received oral leptin from PND6 to PND12. F1 CON females received the same treatment to assess how the ovarian transcriptome responds to additional leptin in the presence of the endogenous surge (Figure 5A). Leptin supplementation elicited markedly different transcriptional responses in F1 LUN and F1 CON ovaries at PND21. In F1 LUN offspring, leptin treatment resulted in 198 downregulated and 45 upregulated genes, whereas the response in CON offspring was predominantly characterized by increased gene expression, with 291 upregulated and only 8 downregulated genes (Figure S6A and Figure S6B). Closer look into genes associated with metabolic and lipid-related processes revealed distinct expression patterns between F1 LUN and F1 CON groups following leptin supplementation (Figure 5B). GSEA revealed positive enrichment of cholesterol metabolism in leptin-treated F1 LUN ovaries, whereas glycolysis/gluconeogenesis was positively enriched in leptin-treated F1 CON ovaries (Figure 5C), indicating that neonatal leptin exposure leads to distinct metabolic transcriptional ovarian responses in the two tested nutritional contexts.

**Fig. 5.**
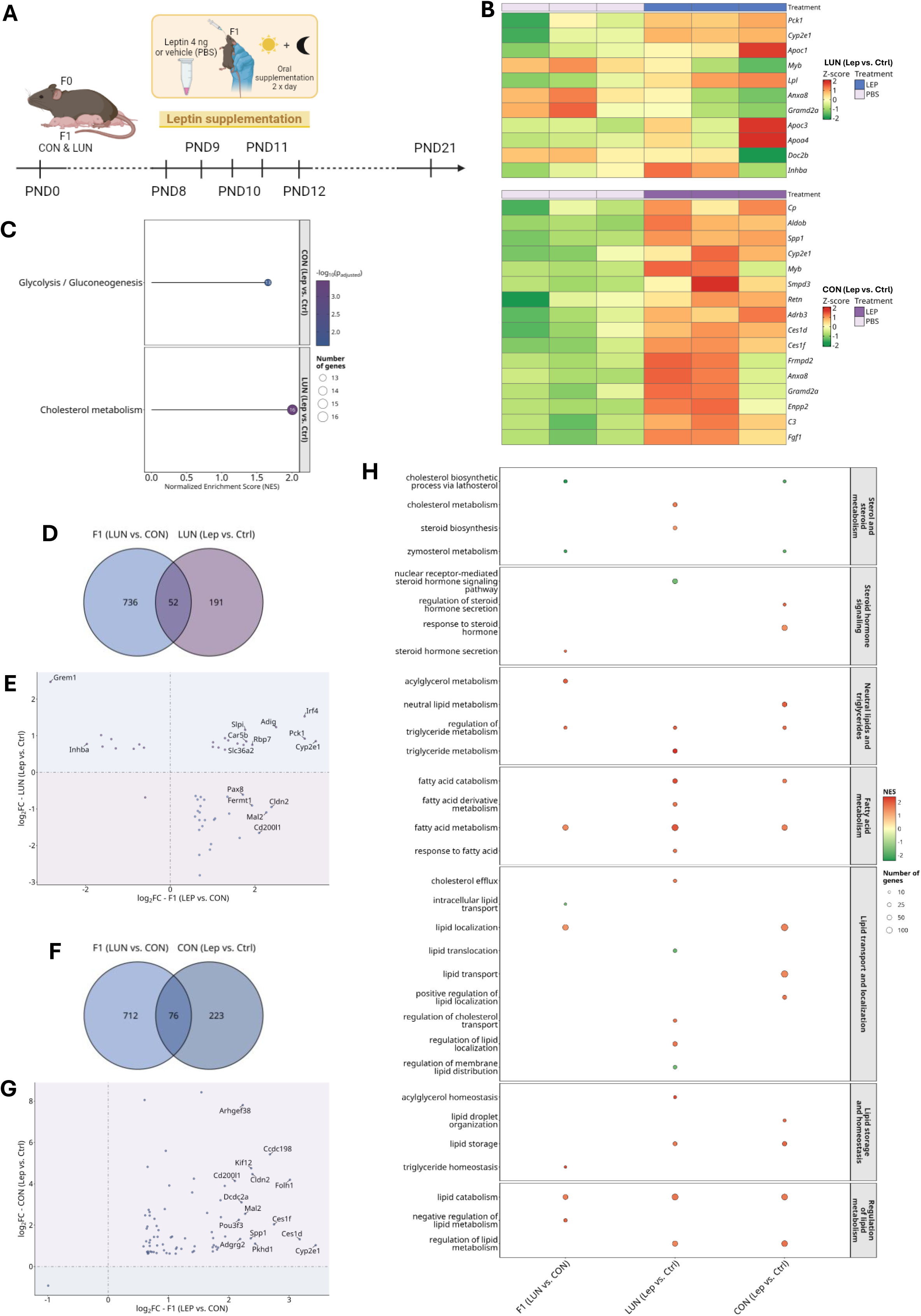
Early-life manipulation of leptin signaling reveals context-dependent ovarian metabolic programming. (A) Experimental design of the leptin supplementation. (B) Heatmaps showing DEGs (adjusted P < 0.05, |log₂FC| ≥ 0.585) associated with steroid, cholesterol, and sterol metabolism, phospholipid binding, lipid catabolism, localization, and transport in F1 LUN (Lep vs. PBS) and F1 CON (Lep vs. PBS). Colors indicate Z-score-normalized gene expression (red, higher; green, lower). (C) GSEA of selected KEGG pathways in F1 CON (Lep vs. PBS) and F1 LUN (Lep vs. PBS) (adjusted P < 0.05). Dot size indicates gene count, while dot color represents −log₁₀(adjusted P). The x-axis shows the normalized enrichment score (NES). (D) Venn diagram showing the overlap of DEGs (adjusted P < 0.05, |log₂FC| ≥ 0.585) between F1 (LUN vs. CON) and F1 LUN (Lep vs. PBS) comparisons. (E) Comparison of the expression profile of DEGs (P-adjusted < 0.05 and |log2 fold change| ≥ 0.585) identified in F1 LUN (Lep vs. PBS) and F1 (LUN vs. CON). The x-axis represents the log_2_FC value in F1 (LUN vs. CON), while y-axis in F1 LUN (Lep vs. PBS). (F) Venn diagram showing the overlap of DEGs (adjusted P < 0.05, |log₂FC| ≥ 0.585) between F1 (LUN vs. CON) and F1 CON (Lep vs. PBS) comparisons. (G) Comparison of the expression profile of DEGs (P-adjusted < 0.05 and |log2 fold change| ≥ 0.585) identified in F1 CON (Lep vs. PBS) and F1 (LUN vs. CON). The x-axis represents the log_2_FC value in F1 (LUN vs. CON), while y-axis in F1 CON (Lep vs. PBS). (H) GSEA of selected lipid metabolism-related GO terms in F1 (LUN vs. CON), F1 CON (Lep vs. PBS), and F1 LUN (Lep vs. PBS) (adjusted P < 0.05). Dot size indicates gene count, and color represents normalized enrichment score (NES; red, positive; green, negative).

We next examined whether neonatal leptin supplementation shifted ovarian gene expression in F1 LUN females toward the F1 CON profile. We compared the response to leptin within the F1 LUN group with the expression differences between unsupplemented F1 LUN and F1 CON ovaries and identified 52 shared (Figure 5D, Figure 5E, and Figure S6C). *Inhba* expression was lower in unsupplemented F1 LUN ovaries than in F1 CON ovaries and increased following leptin supplementation, consistent with a shift toward control levels. *Pck1* and *Cyp2e1*, which were already expressed at higher levels in unsupplemented F1 LUN ovaries than in F1 CON ovaries, increased further following supplementation (Figure 5E). These patterns indicate that neonatal leptin supplementation in F1 LUN females can counteract some undernutrition-associated changes in ovarian gene expression while amplifying others.

We then examined how the ovarian transcriptome of F1 CON females responded to additional leptin in the presence of the endogenous neonatal leptin surge. Comparing this response with the expression differences between unsupplemented F1 LUN and F1 CON ovaries identified 76 common genes (Figure 5F, Figure 5G, and Figure S6D). These included the lipid-associated genes *Ces1d* and *Ces1f*, which were upregulated in both comparisons (Figure 5G). Thus, neonatal leptin supplementation in CON females reproduced the direction of selected undernutrition-associated changes in ovarian gene expression.

Comparing the ovarian responses to leptin supplementation in F1 LUN and F1 CON females identified 92 shared DEGs (Figure S6E and Figure S6F). Most of these genes changed in opposite directions, with higher expression after leptin supplementation in F1 CON ovaries and lower expression in F1 LUN ovaries relative to their respective controls (Figure S6F).

To assess how these changes were reflected at the pathway level, we compared lipid-related gene set enrichment across the maternal undernutrition and leptin-supplemented groups. Maternal undernutrition was associated with positive enrichment of pathways related to fatty acid metabolism, lipid localization and catabolism, and triglyceride metabolism, and with negative enrichment of cholesterol biosynthesis and intracellular lipid transport. In F1 LUN ovaries, leptin supplementation was associated with positive enrichment of cholesterol and steroid metabolic pathways, fatty acid metabolism and catabolism, triglyceride metabolism, and lipid transport and localization. In F1 CON ovaries, leptin supplementation also positively enriched several fatty acid and lipid metabolic processes, including lipid localization and storage, although the enrichment patterns of selected sterol metabolic, lipid transport, and lipid homeostatic pathways differed between nutritional groups (Figure 5H). The two groups also differed in the enrichment of glucose-related and mitochondrial gene sets following supplementation. Gene sets related to mitochondrial respiratory electron transport, ATP synthesis, mitochondrial translation and organization, were negatively enriched in unsupplemented F1 LUN ovaries and positively enriched following leptin supplementation in F1 LUN group. Several of these mitochondrial processes were negatively enriched following leptin supplementation in F1 CON offspring (Figure S6G). Together, these findings support a role for neonatal leptin in linking maternal nutrition to ovarian transcriptional programming. Leptin supplementation counteracted selected undernutrition-associated changes in F1 LUN ovaries, including the negative enrichment of mitochondrial gene sets, while most shared leptin-responsive genes changed in opposite directions in F1 LUN and F1 CON ovaries.

### The lactational environment shapes circulating leptin and ovarian gene expression in offspring

The metabolic phenotype of offspring reflects not only influences established before birth but also those imposed by the postnatal environment. To investigate the contribution of the latter, we performed reciprocal cross-fostering between F2 CC and LL litters at PND1, transferring half of each litter to foster mothers from the opposite group (Figure 6A). At PND21, CC offspring raised by F1 LUN mothers (CC XF) exhibited reduced circulating leptin concentrations compared with CC offspring reared by their biological mothers (CC SM), despite comparable body weight, lean mass, fat mass, adiposity, and gonadal fat *Lep* expression (Figure 6B-D). These endocrine changes were accompanied by alterations in ovarian gene expression that partially resembled those observed in F1 LUN females, including reduced *Inhba* and *Star* expression and increased *Cyp2e1* expression, with a similar trend for *Pck1* (Figure 6E). In contrast, transferring LL offspring to CON foster mothers (LL XF) did not produce corresponding changes in these parameters. Thus, the postnatal environment provided by F1 LUN mothers was sufficient to reproduce selected features of the ovarian molecular phenotype in offspring of control origin, independently of detectable changes in body composition. Together with the neonatal leptin supplementation findings, these results implicate the maternal lactational environment in the establishment of ovarian metabolic and reproductive gene-expression profiles across generations. The concomitant reduction in circulating leptin and ovarian expression of *Inhba* and *Star* in CC XF offspring, alongside the leptin responsiveness of selected ovarian transcriptional pathways, further supports a potential contribution of altered neonatal leptin availability to this process.

**Fig. 6.**
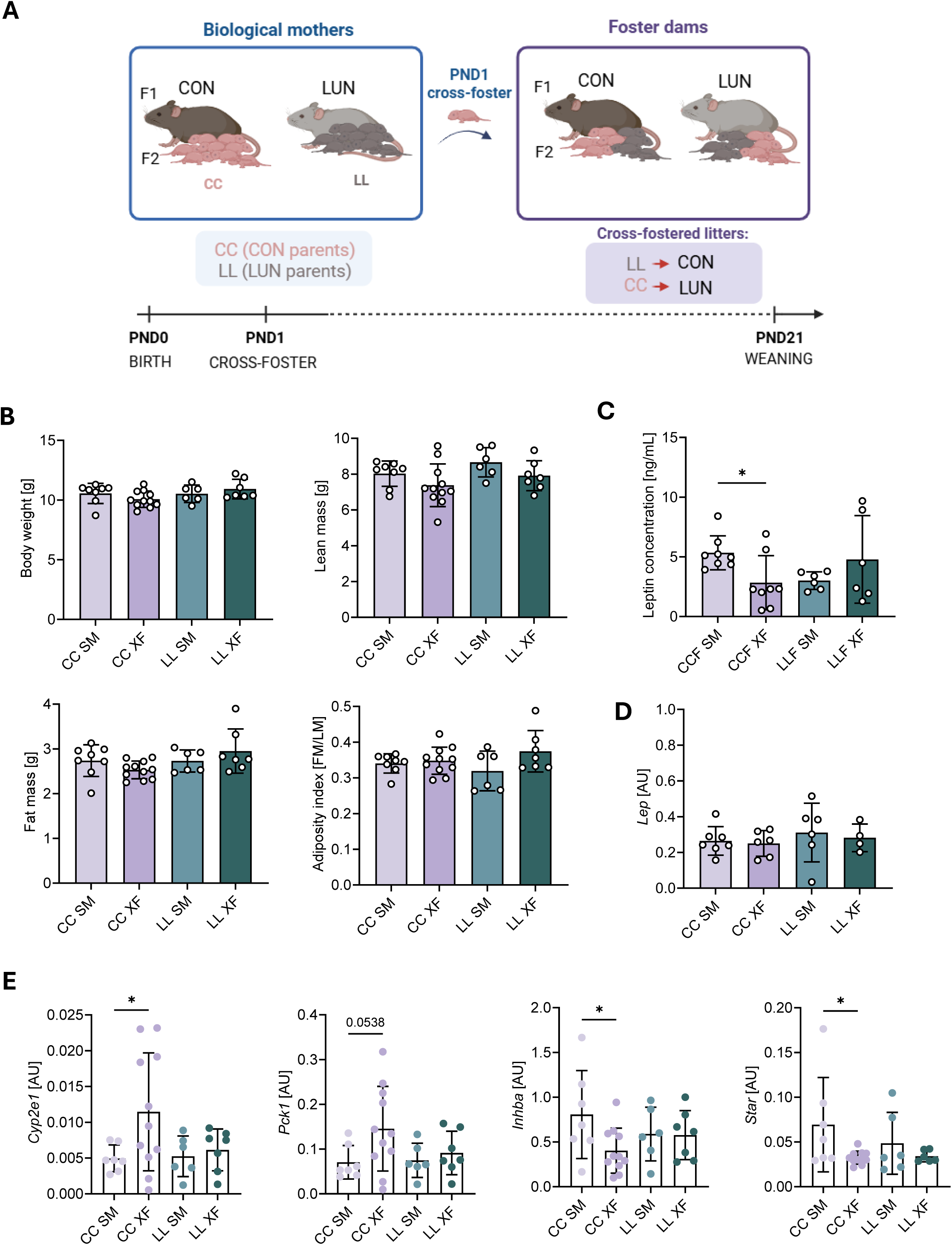
**Cross-fostering identifies the lactational environment as one of the determinants of offspring metabolic and ovarian phenotypes**. (A) Experimental design of the cross-fostering experiment; SM = offspring reared by biological mother; XF = offspring reared by foster mother. (B) Body composition of F2 offspring cross-fostered between control (CON) and LUN F1 females (n = 6-11 mice/group). (C) Circulating leptin levels in F2 offspring cross-fostered between CON and LUN F1 females (n = 6=8 mice/group). (D) *Lep* gene expression in gonadal adipose tissue of F2 offspring cross-fostered between CON and LUN F1 females. (E) Ovarian expression of genes involved in metabolism and follicular development in F2 offspring cross-fostered between CON and LUN F1 females (6-11 mice/group). Data are presented as mean ± SEM. Statistical significance was assessed using one-way ANOVA followed by Šídák’s multiple-comparisons test or the Kruskal–Wallis test followed by Dunn’s multiple-comparisons test (B–E). p < 0.05, **p < 0.01, ***p < 0.001.

## Discussion

Reproductive function requires coordinated metabolic and endocrine regulation, positioning the ovary as a target of early nutritional programming. Here, we show that maternal undernutrition during lactation alters the postnatal signaling environment, with lasting consequences for somatic growth, ovarian development, and reproductive performance. These changes are accompanied by persistent remodeling of ovarian metabolism and oocyte bioenergetics, with the latter potentially reflecting compensatory adjustments that preserve oocyte developmental competence at the examined stage. In the subsequent generation, parental nutritional history shapes distinct ovarian and oocyte metabolic profiles despite attenuated reproductive abnormalities. Neonatal leptin supplementation and reciprocal cross-fostering further implicate the maternal postnatal environment in ovarian metabolic programming across generations.

Alterations in maternal nutritional status have previously been linked to delayed puberty, impaired ovarian development and steroidogenesis, and accelerated reproductive ageing in offspring [19, 20, 21, 22]. Extending these observations, our study identifies ovarian metabolic remodeling following lactational undernutrition, characterized by positive enrichment of selected triglyceride and fatty acid metabolic processes and glucose import-related pathways, alongside reduced enrichment of mitochondrial and glycolytic processes. Previous evidence linking altered ovarian lipid homeostasis to reproductive dysfunction has largely originated from models of obesity and nutritional excess [23, 24, 25]. Beyond overall energy availability, dietary composition itself emerges as an important determinant of ovarian lipid homeostasis. An oleic acid-rich diet has been shown to alter lipid droplet composition in granulosa cells and compromise steroidogenic efficiency [26], whereas high-fat feeding can promote ovarian lipid accumulation even independently of obesity [27]. In our model, reduced enrichment of cholesterol and sterol biosynthetic pathways, together with altered expression of steroidogenesis-associated genes and stage-specific reductions in ovarian steroid levels, suggests a potential disruption in the coordination of lipid metabolism and steroid hormone production. These changes may contribute to impaired follicular development and reproductive function, although differences in follicular composition and steroidogenic cell abundance may also influence the observed transcriptional profiles.

The metabolic characteristics of F1 oocytes provided further insight into the functional implications of ovarian metabolic remodeling following early-life nutritional deprivation. Oocyte developmental competence depends on coordinated metabolic interactions with surrounding somatic cells, including the provision of glucose-derived substrates and regulation of mitochondrial activity [8, 28]. Lipid mobilization and mitochondrial metabolism are essential for oocyte maturation [29, 30], while fatty acid β-oxidation contributes to early embryonic development [31]. In F1 LUN oocytes, increased neutral lipid content and altered lipid droplet organization were accompanied by elevated mitochondrial membrane potential and optical redox ratio, despite unchanged ATP content, mitochondrial DNA copy number, and ROS levels. Altered NAD(P)H and FAD autofluorescence dynamics, which provide insights into cellular redox regulation [32], together with distinct responses to pyruvate, further suggest changes in metabolic regulation and substrate responsiveness. These observations are consistent with altered lipid mobilization and utilization, although direct measurements of substrate-specific flux are needed to establish whether fatty acid oxidation contributes to this metabolic phenotype. Importantly, oocytes from LUN females exhibited no detectable impairment in meiotic spindle organization, fertilization, or preimplantation development. This contrasts with models of maternal obesity, where excessive oocyte lipid accumulation has been associated with mitochondrial dysfunction, lipotoxicity, and reduced developmental competence [23]. The maintenance of developmental potential despite pronounced metabolic remodeling in age-matched oocytes supports the possibility that these alterations represent a compensatory response to early nutritional adversity, potentially sustaining cellular function rather than reflecting overt metabolic dysfunction. Parental nutritional history emerged as an important determinant of ovarian metabolic programming in F2 offspring. Despite shared negative enrichment of mitochondrial gene programs, offspring with exclusively maternal exposure history exhibited alterations in glycolytic, pyruvate metabolic, and glucose transport-related pathways, whereas these responses were largely absent when both parents had experienced early-life undernutrition. Instead, the latter displayed enrichment of lipid metabolic pathways, accompanied by modest positive enrichment of sterol-related processes and elevated estradiol levels in plasma. At the oocyte level, both groups exhibited increased lipid accumulation and altered redox dynamics, whereas exposure histories involving both parents were associated with more pronounced lipid droplet reorganization and a distinct mitochondrial and redox profile. Together with reduced ovulatory responsiveness, this divergence raises the possibility that paternal nutritional history influences how the consequences of maternal early-life adversity are interpreted in offspring, raising the question of how information about parental nutritional experiences is conveyed to the next generation.

One potential route involves the transmission of metabolic information through parental gametes. Maternal nutritional and metabolic conditions can alter oocyte transcriptional and epigenetic profiles, with evidence from subsequent generations and embryo transfer experiments suggesting that oocyte-associated changes may contribute to the intergenerational transmission of metabolic phenotypes [33, 34]. Paternal dietary perturbations have likewise been linked to changes in sperm-borne regulatory RNAs, including microRNAs and tRNA-derived fragments, capable of influencing offspring metabolic regulation [35, 36, 37]. The intergenerational consequences of parental nutritional adversity may arise not only through gamete-associated mechanisms but also through alterations in the maternal gestational and postnatal environments [38, 39, 40]. Evidence from studies involving health-promoting interventions as well as experimental models of obesity further indicates that maternal and paternal influences may exert additive effects on offspring metabolic phenotypes [41, 42, 43]. The more pronounced ovarian metabolic and reproductive alterations observed when both parents had experienced early-life undernutrition are consistent with a cumulative contribution of parental developmental histories, although the underlying mechanisms remain unresolved.

Our analyses of milk composition and leptin availability, together with neonatal leptin supplementation, provide mechanistic insight into how the maternal lactational environment contributes to ovarian and oocyte metabolic programming in F1 generation. Maternal undernutrition reduced milk yield and altered its proteomic composition, including proteins associated with secretory functions and lipid-related processes, indicating that offspring were exposed to changes in both milk availability and composition. Among these alterations, reduced mammary *Lep* expression and milk leptin concentrations identified potent endocrine component of developmental programming. Consistently, F1 LUN females exhibited markedly reduced circulating leptin during early postnatal development, with differences persisting into the peripubertal period but no longer evident after puberty. In contrast, F2 females did not exhibit comparable differences at the examined stages. These observations do not exclude the possibility that reduced leptin availability during lactation, whether milk-derived or systemic, contributes to long-term nutritional programming in offspring.

Neonatal leptin signaling contributes to hypothalamic development, while manipulation of early leptin exposure can produce lasting metabolic consequences [44, 45, 46]. Furthermore, neonatal leptin antagonism can improve metabolic outcomes following postnatal overnutrition, demonstrating that the consequences of manipulating leptin signaling depend on developmental nutritional conditions [47]. In our study, leptin supplementation during the physiological neonatal leptin surge elicited contrasting ovarian transcriptional responses, most prominently in pathways related to mitochondrial respiration, organization, and ATP synthesis. These pathways showed positive enrichment in offspring exposed to lactational undernutrition, reversing the direction of enrichment associated with nutritional restriction, whereas the same treatment negatively enriched several of these pathways in control offspring. These findings identify neonatal leptin availability as a potential component of nutrition-dependent ovarian programming, although whether these effects are mediated by direct ovarian leptin signaling or through systemic neuroendocrine and metabolic pathways remains to be established. Importantly, the persistence of ovarian metabolic alterations in F2 offspring despite the absence of comparable differences in maternal milk leptin and circulating offspring leptin at the examined stages suggests that the intergenerational phenotype is not simply maintained by continued systemic hypoleptinemia. Rather, these findings are consistent with the involvement of additional developmental influences or earlier programming events, although transient changes in leptin signaling outside the sampled periods cannot be excluded.

Reciprocal cross-fostering further supports a role for the maternal postnatal environment in ovarian developmental programming. Control-born offspring nursed by F1 LUN dams exhibited reduced circulating leptin and acquired selected ovarian transcriptional alterations characteristic of directly exposed F1 females, despite unchanged growth and body composition. These findings extend previous evidence linking maternal nutrition and lactational conditions to offspring leptin availability and developmental outcomes [48, 49, 50], demonstrating that the postnatal environment of previously undernourished mothers can induce selected ovarian molecular changes even in offspring of control parental origin. Conversely, transferring LL offspring to control foster mothers did not produce corresponding changes in the examined parameters, revealing an asymmetric response to the maternal environment. Together, these observations support a contribution of the postnatal maternal environment to ovarian programming, while suggesting that its effects may depend on offspring developmental origin and additional influences associated with parental nutritional history.

Our findings extend the concept of developmental nutritional programming beyond systemic metabolic and neuroendocrine regulation to encompass the metabolic organization of the ovary and oocyte. In contrast to the predominantly detrimental consequences of altered oocyte metabolism described under conditions of nutritional excess, early-life nutrient deprivation reveals a more nuanced relationship between metabolic remodeling and reproductive function. This distinction suggests that the long-term consequences of nutritional adversity cannot be inferred from metabolic alterations alone, but must be understood in the context of the functional demands of the reproductive system.

### Limitations of the study

Several mechanistic questions emerge from our findings. Reduced neonatal leptin availability, together with nutrition-dependent ovarian responses to leptin supplementation, supports a role for leptin in postnatal developmental metabolic programming. Further investigation may reveal how leptin signaling interacts with other maternal and systemic factors to shape ovarian function. Similarly, altered oocyte lipid organization and redox dynamics, alongside preserved developmental competence, suggest potential compensatory metabolic adjustments, although the underlying mechanism remains to be defined. Finally, by demonstrating that the postnatal maternal environment can induce selected ovarian molecular alterations, our cross-fostering findings provide a foundation for exploring additional mechanisms of intergenerational metabolic programming, including prenatal and gamete-associated influences. Moreover, although parental nutritional history was associated with distinct ovarian metabolic phenotypes, the absence of a paternal-exposure-only group limits the distinction between independent paternal contributions and potential interactions with maternal nutritional history. Addressing these questions may provide further insight into how parental developmental experiences converge to shape ovarian metabolism across generations.

## Materials and Methods

| REAGENT or RESOURCE | SOURCE | IDENTIFIER |
|---|---|---|
| Antibodies |  |  |
| FITC-conjugated anti-β-Tubulin antibody | Sigma Aldrich, USA | #F2043 |
| Chemicals, peptides, and recombinant proteins |  |  |
| Oxytocin | Biowet Pulawy, Poland | - |
| Bovine serum albumin (BSA), Standard | Thermo Fisher Scientific, USA | # 23209 |
| Trypsin | Promega, USA | #V511A |
| α-Cyano-4-hydroxycinnamic acid (HCCA) | Bruker Daltonics, Germany | #8201344 |
| Paraformaldehyde (PFA) | Avantor Performance Materials, Poland | #BT136950 |
| Killik embedding medium | Bio-optica, Italy | #05-9801 |
| DPX mounting medium | Sigma Aldrich, USA | #06522 |
| TRI Reagent | Molecular Research Center Inc., USA | #TR118 |
| 1-bromo-3-chloropropane (BCP) | Molecular Research Center Inc., USA | #BP151 |
| RNase Inhibitor | Thermo Fisher Scientific, USA | #N8080119 |
| PMSG | MSD Animal Health, Poland | - |
| HyperOVA | KYUDO, Japan | #KYD-010-06-EX |
| hCG | MSD Animal Health, Poland | - |
| M2 medium | Sigma Aldrich, USA | #M7167 |
| Hialuronidase | Sigma Aldrich, USA | #H472 |
| Draq5 | BioStatus, UK | #DR50050 |
| BODIPY™ 493/503 | Thermo Fisher Scientific, USA | #D3922 |
| CellROX™ Orange Reagent | Thermo Fisher Scientific, USA | #C10443 |
| JC-1 Dye | Thermo Fisher Scientific, USA | #T3168 |
| Sodium pyruvate | Thermo Fisher Scientific, USA | #S8636 |
| Pierce® 16% Formaldehyde (w/v), Methanol-free | Thermo Fisher Scientific, USA | #28908 |
| Triton X-100 | Sigma Aldrich, USA | #T8787 |
| BSA, medium supplement | Sigma Aldrich, USA | #A4503 |
| KSOM medium | Sigma Aldrich, USA | #MR-101-D |
| Recombinant Murine Leptin | PeproTech, USA | #430-51 |
| Critical commercial assays |  |  |
| Mouse leptin ELISA kit | Crystal Chem, USA | #90030 |
| Protease inhibitor cocktail | Sigma-Aldrich | #P8340 |
| Pierce Bradford Plus Protein Assay Kits | Thermo Fisher Scientific, USA | #23236 |
| 2-D Clean-Up Kit | GE Healthcare, Sweden | #80-6484-51 |
| CyDye DIGE Fluor minimal dye labeling kit | GE Healthcare, Sweden | #17-0780-89 |
| Peptide Calibration Standard II | Bruker Daltonics, Germany | #8222570 |
| Mouse Androstendione ELISA kit | BlueGene Biotech, China | #E03A0878 |
| Mouse Leptin ELISA Kit | Fine Test Biotech, China | #EM0129 |
| Mouse Progesterone ELISA Kit | Crystal Chem, China | #80559 |
| QIAamp® DNA Mini Kit | QIAGEN, USA | #51306 |
| RNeasy® Mini Kit | QIAGEN, USA | #74106 |
| Agilent RNA 6000 Nano | Agilent Technologies, USA | #5067-1511 |
| TaqMan™ RNA–to Ct1-Step Kit | Thermo Fisher Scientific, USA | #4392653 |
| TruSeq Stranded Total RNA with Ribo-Zero Gold Human/Mouse/Rat kit | Illumina, USA | #RS-122-2301<br>#RS-122-2302 |
| TruSeq Stranded mRNA kit | Illumina, USA | #RS-122-2101<br>#RS-122-2102 |
| PicoPure™ RNA Isolation Kit | Thermo Fisher Scientific, USA | #KIT0204 |
| SuperScript™ IV Single Cell/Low Input cDNA PreAmp Kit | Thermo Fisher Scientific, USA | #11752048 |
| TaqMan™ Fast Advanced Master Mix for qPCR | Thermo Fisher Scientific, USA | #4444556 |
| ARCTURUS® PicoPure DNA Extraction Kit | Thermo Fisher Scientific, USA | #KIT0103 |
| QuantStudio 3D™ Digital PCR 20K Chip Kit v2. | Thermo Fisher Scientific, USA | #A26316 |
| Hematoxylin and Eosin Stain Kit | Abcam, UK | #ab245880 |
| CellTiter-Glo® Luminescent Cell Viability Assay | Promega, USA | #G7570 |
| Deposited data |  |  |
| Ovarian RNAseq | European Nucleotide Archive | #PRJEB129367 |
| Ovarian RNAseq leptin supplementation | European Nucleotide Archive | #PRJEB129454 |
| Milk proteome | ProteomeXchange | #PXD083551 |
| Software and Algorithms |  |  |
| rentez v1.2.4 | Winter, 2017 [51] | https://cran.r-project.org/web/packages/rentrez/ |
| edgeR v4.10.3 | Robinson et al., 2010 [52] | https://bioconductor.org/packages/release/bioc/html/edgeR/ |
| Limma (voom) v3.68.5 | Law et al.,2014 [53];<br>Ritchie et al., 2015 [54] | https://bioconductor.org/packages/release/bioc/html/limma/ |
| org.Mm.eg.db v3.23.0 | Carlson, 2026 [55] | https://bioconductor.org/packages/release/data/annotation/html/org.Mm.eg.db/ |
| R v4.6.1 | R Core Team, 2026 [56] | https://www.r-project.org/ |
| Bioconductor v3.23 | Huber et al., 2015 [57] | https://bioconductor.org/ |
| data.table v1.18.6.1 | Barret et al., 2025 [58] | https://cran.r-project.org/web/packages/data.table/ |
| Readxl v1.5.0 | Wickham & Bryan, 2023 [59] | https://cran.r-project.org/web/packages/readxl/ |
| ComplexHeatmap v2.28.0 | Gu et al., 2016 [60] | https://bioconductor.org/packages/release/bioc/html/ComplexHeatmap/ |
| circlize v0.4.18 | Gu et al., 2014 [61] | https://cran.r-project.org/web/packages/circlize/ |
| ggplot2 v3.3.2 | Wickham, 2016 [62] | https://cran.r-project.org/web/packages/ggplot2/ |
| ggrepel v0.9.8 | Slowikowski, 2024 [63] | https://cran.r-project.org/web/packages/ggrepel/ |
| Patchwork 1.3.2 | Pedersen, 2024 [64] | https://cran.r-project.org/web/packages/patchwork/ |
| FastQC | Babraham Bioinformatics | https://www.bioinformatics.babraham.ac.uk/projects/fastqc |
| Trimmomatic v0.39 | Bolger et al. 2014 [65] | http://www.usadellab.org/cms/?page=trimmomatic&utm |
| STAR v.2.7.11b | Dobin et al. 2013 [66] | https://github.com/alexdobin/STAR/releases/tag/2.7.11b?utm |
| featureCounts v2.0.8 | Liao et al., 2014 [67] | https://subread.sourceforge.net/featureCounts.html |
| DESeq2 v1.42.0 | Love et al., 2014 [68] | https://bioconductor.org/packages/release/bioc/html/DESeq2/ |
| RUVseq v1.42.0 | Risso et al., 2014 [69] | https://bioconductor.org/packages/release/bioc/html/RUVSeq/ |
| ashr v2.2-63 | Stephens, 2017 [70] | https://cran.r-project.org/web/packages/ashr/ |
| IHW v1.36.0 | Ignatiadis et al., 2016 [71] | https://bioconductor.org/packages/release/bioc/html/IHW/ |
| clusterProfiler v4.16.0 | Yu et al., 2012 [72] | https://bioconductor.org/packages/release/bioc/html/clusterProfiler/ |
| ReactomePA v1.56.0 | Yu & He., 2016 [73] | https://bioconductor.org/packages/release/bioc/html/ReactomePA/ |
| DOSE v.4.2.0 | Yu et al., 2015 [74] | https://bioconductor.org/packages/release/bioc/html/DOSE/ |
| biomatRt v2.64.0 | Durinck et al., 2009 [75] | https://bioconductor.org/packages/3.21/bioc/html/biomaRt.html?/ |
| BioRender | BioRender | https://biorender.com |
| GraphPad Prism 11.0.2 | GraphPad Software | https://www.graphpad.com/scientific-software/prism/ |
| Zen Blue 3.14 | Carl Zeiss Microscopy GmbH, Germany | https://www.zeiss.com/microscopy/en/products/software/zeiss-zen.html |
| Fiji (Image J) | Schindelin et al., 2012 [76] | https://imagej.net/software/fiji/ |
| SlideCenter WebViewer | 3DHISTECH Kft, Hungary | https://3dhistech.com/software/webviewer/ |
| Real-time PCR Miner | Zhao & Fernald, 2005 [77] | RRID: SCR_018402 |
| Experimental models: Organisms/strains |  |  |
| Mouse: C57BL/6J mice | In-house colony, Medical University of Bialystok |  |
| Other |  |  |
| 5LJ5 PicoLab® High Energy Mouse Diet | LabDiet, USA | #3005992-220 |
| 5053 PicoLab® Rodent Diet 20 | LabDiet, USA | #3005740-220 |
| Immobiline® DryStrip, pH 3–10 nonlinear, 24 cm | GE Healthcare, Sweden | #17-6002-45 |
| C18 ZipTip® Pipette tips | Merck Millipore, USA | #ZTC18S096 |
| Precast 12.5% polyacrylamide gels | GE Healthcare | #28-9374-51 |
| Gene Ontology (GO) | Gene Ontology Consortium | https://geneontology.org/ |
| KEGG | Kanehisa Laboratories | https://www.kegg.jp/ |
| Reactome | Reactome Consortium | https://reactome.org/ |
| WikiPathways | WikiPathways Consortium | https://www.wikipathways.org/ |

### EXPERIMENTAL MODEL

#### Animals

Wild-type C57BL/6J mice (*Mus musculus*) were bred and maintained at the Animal Facility of the InLife Institute of Animal Reproduction and Food Research, Polish Academy of Sciences (Olsztyn, Poland). Prior to dietary intervention, mice were housed under controlled conditions (21–23°C, 50–60% relative humidity, 12-h light/dark cycle; ≤5 mice/cage) with environmental enrichment and *ad libitum* access to food and water. All procedures were approved by the Local Ethical Committee for Animal Experiments in Olsztyn.

#### Breeding and dietary protocol

At ∼2 months of age, F0 females were mated with sexually mature males. Successful mating was confirmed by the presence of a vaginal plug. At birth (PND0), litters were standardized to eight pups. On PND2, dams and their offspring (F1 generation) were randomly assigned to one of two experimental groups differing in maternal food availability during lactation. In the control group (CON), dams were fed *ad libitum* (5LJ5 PicoLab, LabDiet, USA), whereas in the lactation undernutrition group (LUN), dams received 50% of the average daily food intake of control dams. Upon reaching 2 months of age, F1 females (♀) and males (♂) were mated as CON♀ × CON♂ (CC), LUN♀ × CON♂ (LC), or LUN♀ × LUN♂ (LL) to generate F2 offspring. Weaned F1 and F2 offspring were fed the standard diet *ad libitum* (5053 PicoLab, LabDiet, USA).

### METHOD DETAILS

#### Body weight and composition assessment

From weaning until 10 weeks of age or the day of sacrifice (at the peri- or postpubertal stage), female mice were weighed weekly using a laboratory balance. Body composition was assessed at three distinct stages of reproductive development using nuclear magnetic resonance (Minispec LF90II; Bruker, Germany).

#### Reproductive function monitoring

From PND23, F1 and F2 females were monitored for vaginal opening. Thereafter, estrous cyclicity was assessed by daily vaginal cytology. PBS vaginal smears were examined at 10X magnification (Olympus BX43; Olympus Corporation, Japan), and cycle stages were determined based on characteristic cell populations.

At ∼3 months of age, reproductive capacity was assessed over a 20-week mating period. F1 females were paired as CON♀ × CON♂ or LUN♀ × CON♂, and F2 females as CC♀ × CC♂ or LL♀ × CC♂. The number of litters per female and pups per litter were recorded.

#### Milk collection

Milk ejection was induced by two intraperitoneal administrations of oxytocin (10 IU each; Biowet Pulawy, Poland), at least 10 min apart. Milk was collected from all mammary glands into a single tube using a custom-built vacuum pump under a standardized procedure on lactation day 9. The total recovered milk volume was recorded for each dam. Milk was then diluted 1:1 (v/v) with PBS (137 mM NaCl, 2.7 mM KCl, 10 mM Na₂HPO₄, and 1.8 mM KH₂PO₄, pH 7.4) supplemented with 1 mM phenylmethylsulfonyl fluoride (PMSF) and 0.7% protease inhibitor cocktail (Sigma Aldrich, USA) and centrifuged (2,500 × g ,10 min, 4°C) to obtain the skim milk. The resulting skim milk was divided into aliquots, and leptin concentrations were measured using a commercially available ELISA kit (Crystal Chem, USA) according to the manufacturer’s instructions. Mammary gland tissue was also collected from the dams for subsequent analyses.

#### Milk proteomics

Protein concentration in milk was determined using the Bradford assay (Thermo Fisher Scientific, USA) with BSA as the standard (Thermo Fisher Scientific, USA). For each sample, 200 μg of protein was precipitated using the 2-D Clean-Up Kit (GE Healthcare, Sweden) and resuspended in labelling buffer (7 M urea, 2 M thiourea, 4% (w/v) CHAPS, and 30 mM Tris, pH 8.0). Protein concentration was remeasured after resuspension.

Two separate 2D-DIGE experiments were performed, comparing F0-LUN with F0-CON and F1-LUN with F1-CON. Samples (50 μg protein) were labeled with 400 pmol CyDye DIGE Fluor Cy3 or Cy5 minimal dye according to the manufacturer’s instructions (GE Healthcare, Sweden). Dye assignments and preparation of experiment-specific Cy2 internal standards are described in Table S2. Labeled samples and Cy2 standard were combined and loaded onto 24-cm nonlinear pH 3–10 Immobiline DryStrips (GE Healthcare, Sweden) by passive in-gel rehydration (18 h), and focused to 60 kVh using an IPGphor system (GE Healthcare, Sweden). Following reduction and alkylation, proteins were separated on precast 12.5% SDS-PAGE gels using an Ettan DALT six system (GE Healthcare, Sweden). Gels were scanned using a Typhoon FLA 9500 (GE Healthcare, Sweden) and analyzed with DeCyder v 7.2 (GE Healthcare, Sweden). Cy2-normalized spot abundances were compared within each generation using unpaired Student’s t-tests with FDR correction (p < 0.05). Selected spots were excised and digested overnight at 37°C with trypsin (Promega, USA) in 15 mM ammonium bicarbonate. Peptides were desalted using C18 ZipTips (Merck Millipore, USA) and eluted onto MALDI target plate (Bruker Daltonics, Germany) with 5 mg/mL α-cyano-4-hydroxycinnamic acid (HCCA; Bruker Daltonics, Germany) in 50% acetonitrile and 0.1% trifluoroacetic acid.

Spectra were acquired on an Autoflex Speed MALDI TOF/TOF mass spectrometer (Bruker Daltonics, Germany) externally calibrated with Peptide Calibration Standard II (Bruker Daltonics, Germany). MS spectra were recorded in positive-ion reflectron mode (m/z 500–3,500). Abundant precursor ions, excluding trypsin autolysis and background ions, were selected for MS/MS. PMF and MS/MS data were combined in BioTools and searched using Mascot v2.4.1 (Matrix Science, UK) against all NCBI Protein FASTA sequences retrieved using “Mus musculus”(July 18, 2026;1,886,686 sequences). Search parameters were trypsin specificity, up to one missed cleavage, fixed carbamidomethylation (C), variable oxidation (M), monoisotopic masses, +1 precursor charge, 100-ppm precursor tolerance, 0.7-Da fragment tolerance. The Mascot significance threshold was p < 0.05. Identifications required at least two unique peptides.

#### Proteomic data analysis

Following protein identification against the NCBI non-redundant database, protein records were mapped to mouse genes using their GenInfo Identifiers (GIs), NCBI annotations, and the rentrez package [51]. Three records lacked direct NCBI Gene links, including two Protein Data Bank (PDB) structure chains corresponding to α-lactalbumin and hemoglobin β and one record from the international ImMunoGeneTics information system. These were manually assigned to *Lalba*, *Hbb-bs*, and *Igha*, respectively, based on their protein annotations. One identification corresponding to a gag protein could not be mapped to a mouse gene and was excluded.

Spots were grouped by GI accession, and consistency among spots assigned to the same protein was assessed using pairwise Spearman correlations of their abundance profiles, summarized as Fisher-averaged means for identifications represented by at least two spots. In F0, spots 584, 705, 1097, and 1165 were excluded due to inconsistent abundance profiles, and spot 1196 was excluded because its partial accession could not be resolved. No spots were excluded in F1. Isoform labels corresponded to the best-matching database entries.

To investigate whether differentially abundant milk proteins originated from the milk-secreting mammary epithelium, we reanalyzed publicly available RNA-seq data from FACS-sorted luminal and basal mammary epithelial cells isolated from virgin, pregnant, and lactating mice (GSE60450) [15]. Gene-level counts were converted to log2 counts per million (CPM) using edgeR [52], and differential expression between lactating and virgin luminal cells was assessed using limma-voom [53, 54]. Protein-coding genes annotated in org.Mm.eg.db [55] were ranked by their mean log2 CPM in lactating luminal cells. Enrichment of genes encoding differentially abundant proteins among the top 1% most highly expressed genes was assessed separately for each generation using one-sided hypergeometric tests. To account for the generally high expression of secreted proteins, enrichment was also evaluated using a restricted background of genes annotated to the extracellular space (GO:0005615; Gene Ontology Consortium, 2023).

Differentially abundant proteins were visualized as gene-level heatmaps using ComplexHeatmap [60] and circlize [61]. Log10-transformed spot abundances were standardized to z-scores across samples within each generation, and the median z-score of all spots assigned to each gene was displayed. F0 and F1 were shown side by side on shared gene rows, grouped according to whether differential abundance was observed in both generations, F0 only, or F1 only. All analyses were performed in R [56] using Bioconductor [57], data.table [58], and readxl [59]. Additional visualizations were generated using ggplot2 [62], ggrepel [63], and patchwork [64].

#### Tissue collection

Tissues were collected from F1 and F2 female offspring at three developmental stages: weaning (PND21), peripuberty, and postpuberty. Peripuberty was defined as the first *diestrus* following the first *estrus*, marking reproductive axis activation, whereas postpuberty was defined as *diestrus* after ≥7 consecutive regular estrous cycles, indicating established reproductive maturity.

#### Hormone level measurement

Under isoflurane anesthesia, blood samples were obtained by cardiac puncture and transferred into tubes an anticoagulant solution composed of 0.3 M EDTA (Sigma Aldrich, USA) and 1% acetylsalicylic acid (Sigma Aldrich, USA). Plasma was isolated by centrifugation and stored at −20°C until analysis. Plasma concentrations of leptin, androstenedione, and progesterone were determined using commercially available mouse-specific ELISA kits (Mouse Leptin ELISA Kit, FineTest Biotech, China; Mouse Androstenedione ELISA Kit, BlueGene Biotech, China; and Mouse Progesterone ELISA Kit, Crystal Chem, USA, respectively), according to the manufacturers’ instructions. 17β-estradiol (E2) in plasma was measured by ELISA adapted from Meyer et al. [78] following methyl tert-butyl ether (MTBE) extraction. Samples were analyzed in duplicate, with concentrations corrected for reduced plasma volumes where applicable.

#### Ovarian histology and follicle quantification

Ovaries were fixed in 4% paraformaldehyde (PFA) in PBS, cryoprotected in sucrose, embedded in Killik cryostat embedding medium (Bio-Optica, Italy), and cryosectioned at 7 μm. Every fifth section was stained with hematoxylin and eosin (Abcam, UK) and scanned using a Pannoramic MIDI whole-slide scanner (3DHISTECH Kft., Hungary) for morphological assessment. Follicles containing an oocyte with a visible nucleus were classified as primary, secondary, early antral, or antral/preovulatory based on size and granulosa cell morphology. Ovarian volume was estimated from section areas as V = 5 × Σ(Ai × 7 μm), where *Ai* represents the area of the *i*-th ovarian section, *n* is the total number of sections analyzed, 7 μm is the thickness of a single section, and the correction factor of 5 accounts for the analysis of every fifth section.

#### RNA isolation and gene expression measurement

Total RNA was extracted from ovarian and mammary gland tissues using TRI Reagent (Molecular Research Center Inc., USA), followed by phase separation with 1-bromo-3-chloropropane (BCP; Molecular Research Center Inc., USA). After centrifugation, the RNA-containing aqueous phase was collected and further purified using RNeasy Mini spin columns (Qiagen, Germany). RNA quantity was assessed using a NanoDrop spectrophotometer (Thermo Fisher Scientific, USA) and a DS-11 spectrophotometer (DeNovix Inc., USA), while RNA integrity was evaluated using an Agilent 2100 Bioanalyzer (Agilent Technologies, USA). Gene expression was analyzed in duplicate by TaqMan™ RNA–to Ct1-Step Kit (Thermo Fisher Scientific, USA) using TaqMan™ Gene Expression Assays (Thermo Fisher Scientific, USA; Table S3) gene-specific primer/probe sets with 10 or 15 ng of total RNA used as template per reaction. Reactions were performed on a ViiA™ 7 Real-Time PCR System (Thermo Fisher Scientific, USA). Relative gene expression was calculated using PCR Miner [77] and normalized to *Ppib* and *Hprt*, identified as the most stable reference genes by NormFinder [79].

#### RNA sequencing

RNA sequencing (RNA-seq) was performed using Illumina sequencing platforms. For ovarian samples from the F1 and F2 generations, RNA-seq libraries were prepared using the TruSeq Stranded Total RNA with Ribo-Zero Gold Human/Mouse/Rat kit (Illumina, USA) and sequenced on a NovaSeq 6000 platform (Illumina, USA) with 2 × 150-bp paired-end reads. For ovarian samples from the leptin supplementation experiment, libraries were prepared using the TruSeq Stranded mRNA kit (Illumina, USA) and sequenced on a NovaSeq X platform (Illumina, USA) with 2 × 150-bp paired-end reads. The quality of raw reads was evaluated using FASTQC (Babraham Bioinformatics). Following low-quality reads and adapter sequences were removed using Trimmomatic [65]. The obtained reads were mapped to the mouse reference genome (GRCm39) using STAR software [66]. After reads mapping, raw counts per gene were calculated by featureCounts [67]. Differentially expressed genes (DEGs) as well as corresponding P-adjusted values, were determined using the R statistical software [56] and the DESeq2 package [68], which fits negative binomial generalized linear models (GLM) for differential expression testing. RUVseq [69] was used to identify unwanted sources of variation, which were included as covariates in the GLM model. Log-fold change shrinkage was performed using the lfcShrink function with the ashr package [70]. To improve the power of detecting differentially expressed genes while controlling the false discovery rate, independent hypothesis weighting (IHW) [71] was applied during multiple testing correction, leveraging gene-level covariates to assign data-driven weights to hypothesis tests. The significance threshold for differential expression was set at a P-adjusted < 0.05 and a |log2 fold change (log2FC)| ≥ 0.585.

Functional enrichment and pathway analyses were performed in R using clusterProfiler [72], ReactomePA [73], DOSE [74], biomaRt [75], and org.Mm.eg.db [55]. Gene Ontology (GO), Kyoto Encyclopedia of Genes and Genomes (KEGG), Reactome, and WikiPathways were used as functional and pathway annotation resources.

Over-representation analysis (ORA) was performed on differentially expressed genes (DEGs), with all genes detected in the experiment used as the background gene universe. Gene set enrichment analysis (GSEA) was performed using genes pre-ranked by the Wald statistic obtained from DESeq2 differential expression analysis. Terms and pathways with an P-adjusted value < 0.05 were considered statistically significant. The visual representation of the results was generated using R software as well as the ggplot2 [62] and ComplexHeatmap [60] packages.

#### Superovulation protocol for oocyte collection

Sexually mature females (2–3 months old) were superovulated with 7.5 IU pregnant mare serum gonadotropin (PMSG; MSD Animal Health, Poland), followed by 10 IU human chorionic gonadotropin (hCG; MSD Animal Health, Poland) 48 h later. For mtDNA copy number and redox analyses, 0,1 mL HyperOva (KYUDO, Japan) was used instead of PMSG. The following morning after hCG injection, mice were euthanized by cervical dislocation under isoflurane anesthesia. Cumulus–oocyte complexes (COCs) were recovered from the oviducts and denuded using 400 µg/mL hyaluronidase solution (Sigma Aldrich, USA) to obtain MII oocytes.

#### Fluorescence-based assessment of oocyte metabolic status

Oocyte lipid content, mitochondrial membrane potential (ΔΨm), and intracellular reactive oxygen species (ROS) levels were assessed using BODIPY™ 493/503, JC-1, and CellROX™ Orange fluorescent probes (Thermo Fisher Scientific, USA), respectively.

For lipid analysis, oocytes were incubated with 2 μg/mL BODIPY 493/503 for 30 min at 37.5°C in a humidified atmosphere containing 5% CO₂, washed in M2 medium, and immediately imaged using a Zeiss Axiovert fluorescence microscope (Carl Zeiss, Germany) equipped with AxioCam HRm digital camera. Lipid content was quantified as the integrated fluorescence signal across the Z-stack (7-μm intervals). Images were deconvolved using ZEN Blue v3.11, and lipid droplets were manually counted across optical sections while avoiding duplicate counts.

For ΔΨm assessment, oocytes were incubated with 2 μM JC-1 for 30 min at 37.5°C in a humidified atmosphere containing 5% CO₂. Z-stacks of 10 optical sections (5.5-μm intervals) were acquired at excitation/emission wavelengths of 450–490/500–550 nm for JC-1 monomers and 538–562/570–640 nm for JC-1 aggregates. ΔΨm was expressed as the ratio of integrated red-to-green fluorescence across the Z-stack.

For ROS analysis, oocytes were incubated with 5 μM CellROX Orange for 30 min at 37.5°C in a humidified atmosphere containing 5% CO₂. A single image at the equatorial plane was acquired at excitation/emission wavelengths of 538–562/570–640 nm, and ROS levels were quantified as the mean fluorescence intensity of the entire oocyte.

Unstained oocytes served as negative controls for JC-1 and CellROX Orange staining. Fluorescence measurements were normalized to the mean value of the corresponding control oocytes collected and imaged on the same day (CON for F1 and CC for F2).

#### Assessment of oocytes redox status and response to pyruvate supplementation

Oocyte metabolic status was assessed non-invasively based on NAD(P)H and FAD autofluorescence using a confocal microscope (LSM 800; Carl Zeiss, Germany) equipped with a LD Plan-Neofluar 40×/0.6 NA objective. NAD(P)H was excited at 405 nm and detected at 435–485 nm, whereas FAD was excited at 488 nm and detected at 505–550 nm. Mean fluorescence intensity was quantified using ZEN Blue v3.11 (Carl Zeiss, Germany) within manually defined ROIs encompassing individual oocytes, with the same oocytes monitored at baseline (0 min) and after 10 and 20 min. The optical redox ratio (ORR) was calculated as FAD/[FAD + NAD(P)H] [80, 81].

Baseline NAD(P)H and FAD autofluorescence and ORR were determined in M2 medium (Sigma Aldrich, USA). Following a 20-min baseline observation period, groups of five oocytes were exposed to sodium pyruvate (Thermo Fisher Scientific, USA) at final concentrations of 0.8, 4, or 10 mM, while control oocytes received M2 medium alone. NAD(P)H and FAD autofluorescence was subsequently reassessed, and the ORR was recalculated to evaluate pyruvate-induced changes in oocyte redox status.

#### ATP level quantification

Intracellular ATP content was quantified using the CellTiter-Glo® Luminescent Cell Viability Assay (Promega, USA) according to the manufacturer’s instructions. For each animal, 30 oocytes were transferred to a 96-well plate in 50 μL of M2 medium and mixed with an equal volume (50 μL) of CellTiter-Glo® Reagent. The plate was mixed for 2 min and subsequently incubated for 10 min at room temperature in the dark to stabilize the luminescent signal. Luminescence was then measured using a MyGlo™ Reagent Reader (Promega, USA). Background signals were determined in parallel using CellTiter-Glo® Reagent mixed with M2 medium and M2 medium alone, and the corresponding background luminescence was subtracted from all sample readings.

#### Spindle staining

Matured oocytes were individually fixed in 4% formaldehyde prepared by dilution of 16% methanol-free formaldehyde (Thermo Fisher Scientific, USA) for 30 min at room temperature (RT), followed by permeabilization with 0.5% Triton X-100 (Sigma Aldrich, USA) for 30 min at RT. Oocytes were subsequently blocked in 3% BSA for at least 12 h at 4°C. To visualize the meiotic spindle, oocytes were incubated with FITC-conjugated mouse monoclonal anti-β-tubulin antibody (Sigma Aldrich , USA; 1:50) for 1.5 h at 37.5°C. Next, oocytes were washed in 3% BSA and incubated in 12.5 μM Draq 5 (BioStatus, UK) in 4°C until the time of imaging. Fluorescence images were acquired using an inverted laser-scanning confocal microscope LSM 510 META (Carl Zeiss, Germany).

#### Mitochondrial DNA Copy Number Analysis

Mitochondrial DNA (mtDNA) copy number was quantified in individual oocytes by digital PCR (dPCR). Genomic DNA was isolated from single oocytes using the ARCTURUS® PicoPure® DNA Extraction Kit (Thermo Fisher Scientific, USA) according to the manufacturer’s instructions. Absolute mtDNA copy number was determined using the QuantStudio 3D Digital PCR platform (Thermo Fisher Scientific, USA) with a TaqMan™ assay targeting the mitochondrial *Nd1* gene (Mm04225274_s1). Undiluted DNA obtained from individual oocytes was analyzed using QuantStudio 3D Digital PCR 20K Chip Kit v2 (Thermo Fisher Scientific, USA) following the manufacturer’s recommended workflow. PCR amplification was performed using standard cycling conditions recommended for the assay, and endpoint fluorescence was analyzed using QuantStudio 3D AnalysisSuite software (Thermo Fisher Scientific, USA). Absolute mtDNA copy numbers were calculated based on Poisson statistics and expressed as mtDNA copies per oocyte.

#### *In vitro* fertilization

Epididymal spermatozoa were collected from F1 males and capacitated in 0.5 mL of sperm capacitation medium [82] supplemented with 5 mg/mL BSA (Sigma Aldrich, USA) for 1.5–2 h at 37.5°C in a humidified atmosphere containing 5% CO₂.

Ovulated oocytes surrounded by cumulus cells were collected from the oviducts of superovulated females (0.1 mL HyperOva followed 48 h later by 10 IU hCG) and transferred into 100-µL droplets of fertilization medium [83]. Subsequently, 10 µL of capacitated sperm suspension (∼2 × 10⁷ spermatozoa/mL) was added to each droplet, and gametes were co-incubated for 4 h under the same culture conditions.

Following fertilization, presumptive zygotes were washed in fertilization medium and loosely attached spermatozoa were removed by gentle pipetting. Zygotes were then transferred to KSOM medium (Sigma Aldrich , USA) and cultured under standard embryo culture conditions. Embryonic development was monitored at 24, 48, 72 and 96 hrs post insemination and the number of embryos reaching successive developmental stages (2-cell, 4-cell, morula, and blastocyst stage, respectively) was recorded. Developmental efficiency at each stage was calculated as the percentage of fertilized oocytes that progressed to the respective developmental stage.

#### RNA isolation, cDNA preamplification, and gene expression analysis in blastocysts

For subsequent molecular analyses, total RNA was isolated from samples containing three or six blastocysts using the PicoPure™ RNA Isolation Kit (Thermo Fisher Scientific, USA) according to the manufacturer’s instructions. Samples in Extraction Buffer were stored at −80°C until RNA purification, and RNA was eluted in 11 µL of Elution Buffer. Reverse transcription and cDNA preamplification were performed using the SuperScript™ IV Single Cell/Low-Input cDNA PreAmp Kit (Thermo Fisher Scientific, USA), with 1 µL of isolated RNA used per reaction. cDNA was preamplified for 20 cycles and diluted 1:10 prior to PCR analysis. Gene expression was analyzed using TaqMan™ Fast Advanced Master Mix with TaqMan™ Gene Expression Assays and gene-specific primer/probe sets (Thermo Fisher Scientific; Table S3), using 3 µL of diluted preamplified cDNA as template per reaction. Reactions were performed on a ViiA™ 7 Real-Time PCR System (Thermo Fisher Scientific). Relative gene expression was normalized to *Ppib* as the reference gene.

#### Leptin supplementation

F1-generation pups from both the CON and LUN groups received oral leptin supplementation during lactation, from postnatal day (PND) 8 to PND 12. Leptin was administered at a dose of 4 ng twice daily, with the first administration at approximately 9:00 AM and the second approximately 8 h later. Control pups received an equivalent volume of PBS following the same administration schedule.

#### Cross-foster experiment

CON and LUN females were bred with males from their respective experimental groups. Following confirmation of mating by the presence of a vaginal plug, males were removed from the cages. The day of birth was designated as postnatal day (PND) 0. On PND1, pups from the CC (CON parents) and LL (LUN parents) groups underwent cross-fostering between CON and LUN dams. Within each litter, half of the pups remained with their biological mother (SM), while the other half were transferred to a foster dam from the opposite experimental group (XF). Litter size was standardized to eight pups.

### QUANTIFICATION AND STATISTICAL ANALYSIS

Statistical analyses were performed using GraphPad Prism v10.6.1 (GraphPad Software, USA). Data are presented as mean ± SEM or median, as appropriate. To avoid relying on a single litter, offspring were sampled from at least three litters per group, with more than three litters represented in most groups. The F1 LUN PBS group in the neonatal leptin supplementation experiment was the sole exception, with ovaries sampled from two litters. Statistical tests were selected based on the experimental design and data distribution. Comparisons between two groups were performed using unpaired two-tailed Student’s t-tests or Mann–Whitney U tests, whereas multiple-group comparisons were analyzed using one- or two-way ANOVA with appropriate multiple-comparison tests, or Kruskal–Wallis tests, as indicated in the figure legends. Nonparametric tests were used when assumptions for parametric testing were not met and for analyses with n = 3. Potential outliers were assessed using the ROUT method implemented in GraphPad Prism. Statistical significance was defined as p < 0.05.

#### Materials availability

This study did not generate new unique reagents.

#### Data and code availability

- The mass spectrometry proteomics data for mouse milk samples have been deposited to the ProteomeXchange Consortium via the PRIDE [84] partner repository with the dataset identifier PXD083551 and 10.6019/PXD083551.

- The RNA-seq data for the mouse F1 and F2 ovaries have been deposited in the European Nucleotide Archive (ENA) under the accession number PRJEB129367.

- The RNA-seq data for the mouse oocytes after leptin supplementation can be accessed through the ENA under the accession number PRJEB129454.

- The mouse milk mass spectrometry proteomics data were compared with RNA-seq data for mouse mammary gland glandular epithelium available at the Genome Sequence Archive (GSA) under the accession number GSE60450.

- This paper does not report the original code.

## Acknowledgements

This study was supported by the National Science Center in Poland (2018/31/B/NZ4/03527), Leading National Research Centre (KNOW) Scientific Consortium “Healthy Animal-Safe Food” (decision of Ministry of Science and Higher Education No. 05–1/KNOW2/2015; grant number KNOW2017/IRZiBŻ/GG/01/2), and InLife Institute research funds (FBW/2025/ZPPiR). We extend our gratitude to Katarzyna Gromadzka-Hliwa and Alicja Żochowska-Klepańska for their invaluable technical support. We also express our gratitude to Damian Panas for the initial assessment of NGS data and Krzysztof Witek from Cell Analysis Laboratory (InLife) for support in image analysis.

## Author contributions

DG-K - Conceptualization, Data Curation, Formal Analysis, Investigation, Methodology, Resources, Validation, Visualization, Writing (Original Draft), Writing (Review and Editing); AA - Conceptualization, Formal Analysis, Investigation, Methodology; MAD - Data Curation, Formal Analysis, Investigation, Visualization; MMG - Investigation, Methodology; TM - Data Curation, Formal Analysis, Resources, Software, Visualization; KM - Data Curation, Formal Analysis, Resources, Software, Visualization, MR - Investigation, Methodology, Resources; MS - Investigation, Methodology, Resources; A-KH - Investigation, Methodology, Resources; SEU - Investigation, Methodology, Resources; MMK - Conceptualization, Data Curation, Formal Analysis, Funding Acquisition, Investigation, Methodology, Project Administration, Supervision, Validation, Visualization, Writing (Original Draft), Writing (Review and Editing).

All authors have read and approved the final manuscript and agree to be accountable for all aspects of the research in ensuring that the accuracy or integrity of any part of the work are appropriately investigated and resolved.

---

**Fig. S1.**
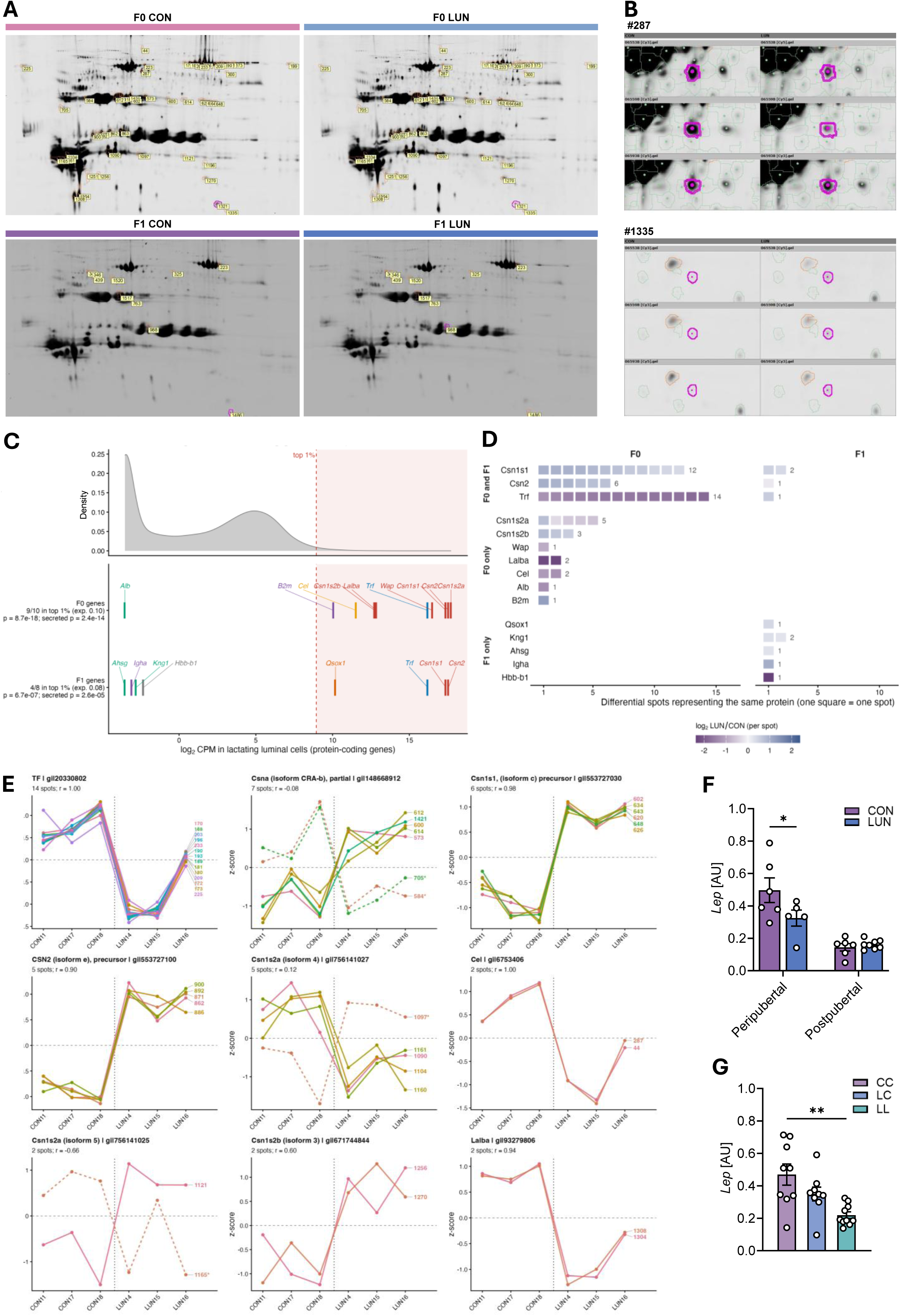
Proteomic characterization of milk composition following maternal undernutrition, related to Fig. 1. (A) Representative 2D-DIGE gel images highlighting differentially abundant protein spots in milk collected from F0 and F1 dams on lactation day 9. (B) Representative spot images illustrating differences in protein abundance between CON and LUN milk samples for protein spots 287 and 1335 in F0 dams. (C) Expression of the genes encoding the differentially abundant milk proteins in lactating luminal mammary epithelial cells (GSE60450; Fu et al., 2015). The upper panel shows the distribution of log2 CPM across all protein-coding genes, and the dashed line marks the top 1% of expression. Ticks in the lower panel show the genes encoding the proteins changed in F0 and in F1, colored by functional category. The number of genes in the top 1% was compared with the number expected by chance using a one-sided hypergeometric test, with all protein-coding genes as the background and again with only secreted (GO:0005615) genes as the background. (D) Number of differentially abundant 2D-DIGE spots assigned to each gene in F0 and F1 milk. Each square represents one spot. (E) Abundance profiles of 2D-DIGE spots assigned to the same database identification (GI) in F0 milk on lactation day 9, shown for identifications represented by at least two spots. Values are spot abundances z-scored across samples, and r is the Fisher-averaged pairwise Spearman correlation between spots before exclusion. Dashed lines and asterisks mark spots excluded from further analyses. (F) *Lep* expression in gonadal adipose tissue of adult F1 females (n = 5-8/group). (G) *Lep* expression in gonadal adipose tissue of F2 offspring at PND21 (n = 9-10/group).

**Fig. S2.**
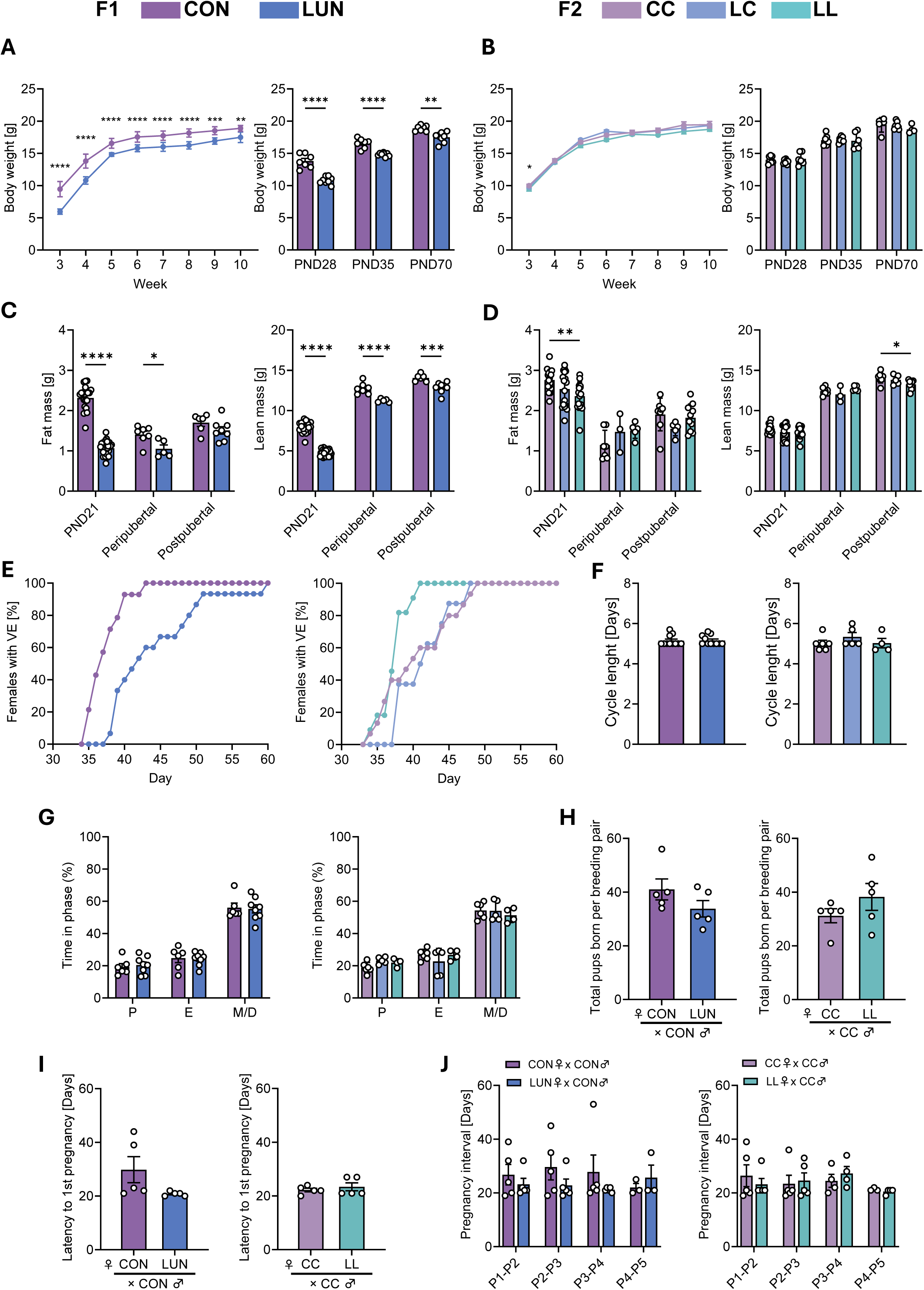
Long-term effects of early postnatal remodeling of the milk environment on body composition and reproductive efficiency, related to Fig. 2. (A) BW changes over 7 weeks after weaning in female F1 progeny (n = 7-8/group). (B) BW changes over 7 weeks after weaning in female F2 progeny (n = 4-7/group). (C) Changes in fat and lean mass on PND21 (weaning), at the peri-pubertal stage, and upon attainment of full reproductive maturity in F1 female offspring (PND21, n = 21-27/group; peripubertal, n = 5-6/group; postpubertal n = 6-8). (D) Changes in fat and lean mass on PND21 (weaning), at the peri-pubertal stage, and upon attainment of full reproductive maturity in F2 female offspring (PND21, n = 15-17/group; peripubertal, n = 3-7/group; postpubertal n = 5-10/group). (E) Cumulative percentage of in F1 and F2 female offspring exhibiting VE over postnatal days in F1 and F2 female offspring. VE, vaginal estrus (F1, n = 11-15/group; F2, n = 8-15). (F) Length of individual estrous cycles in F1 and F2 female offspring (F1, n = 11/group; F2 n = 4-6/group). (G) Percentage of time spent in each estrous cycle phase in F1 and F2 females. D/M, *diestrus*/*metestrus*; P, *proestrus*; E, *estrus* (F1, n = 6-8/group; F2, n = 4-6/group). (H) Total number of pups delivered by F1 and F2 females during the 20-week breeding period (n = 5/group). (I) Time from breeding to first litter delivery in F1 and F2 females (n = 5/group). (J) Time intervals between consecutive pregnancies in F1 and F2 females. P, pregnancy (n = 3-5/group). Data are presented as mean ± SEM. Statistical significance was assessed using two-way ANOVA followed by Šídák’s (A, C, G for F1, and J) or Dunnett’s (B, D, and G for F2) multiple-comparisons test; the Mann–Whitney U test (H and I); or one-way ANOVA followed by Dunnett’s multiple-comparisons test (F, H, and I). *p < 0.05, **p < 0.01, ****p < 0.0001.

**Fig. S3.**
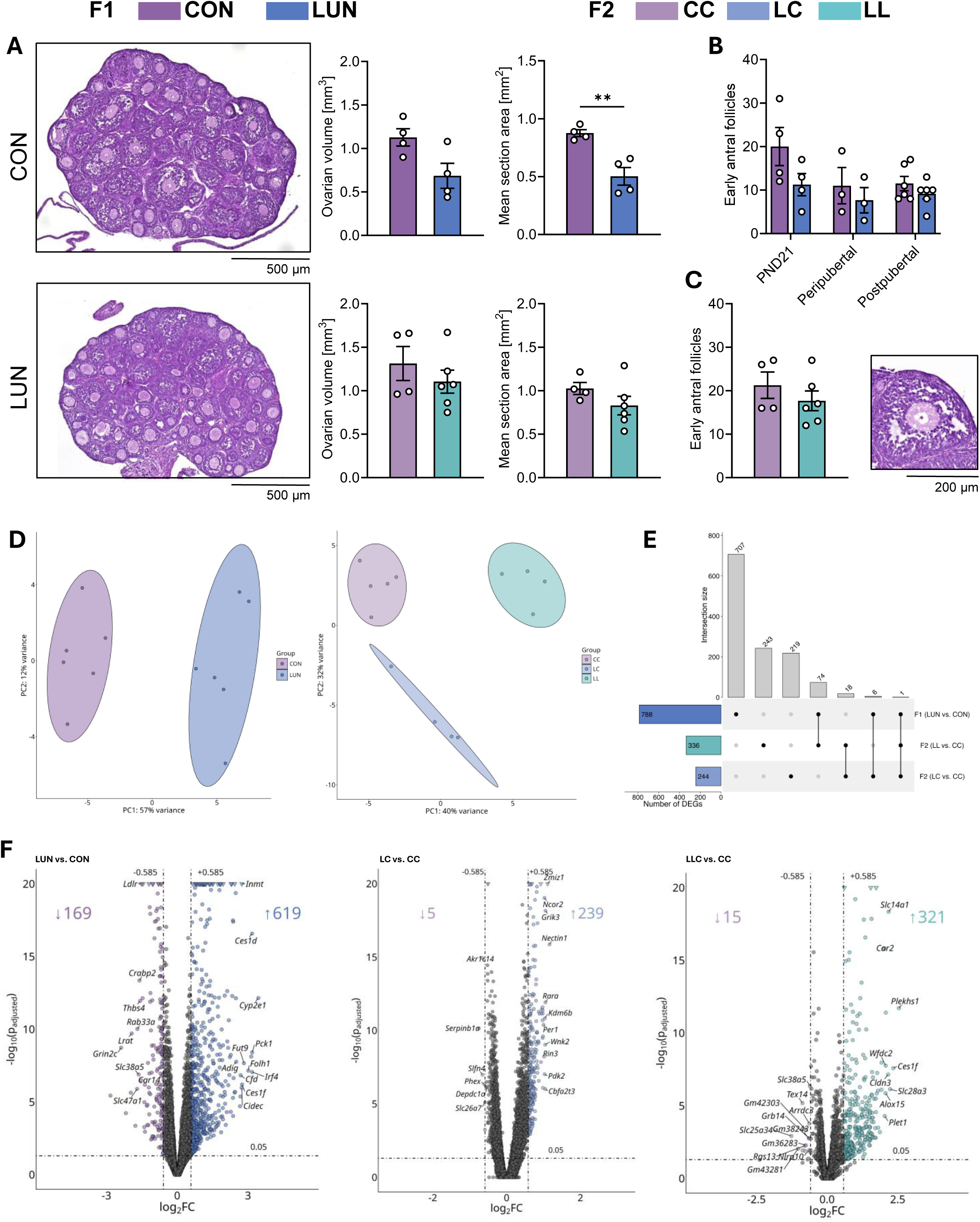
Characterization of ovarian structural, endocrine and metabolic remodeling in F1 and F2 female offspring, related to Fig. 3. (A) Ovarian volume and ovarian cross-sectional area in F1 and F2 female offspring on PND21 (F1: n= 4/group; F2: n = 4-6/group). (B) Early antral follicle numbers at PND21 (weaning), during the peri-pubertal stage, and at full reproductive maturity in F1 female offspring, and at PND21 in F2 female offspring (PND21, n = 4/group; peripubertal, n = 3/group; postpubertal n = 6). (C) Early antral follicle numbers at PND21 (weaning) in F2 female offspring (n = 4-6/group). (D) PCA of gene expression profiles in the F1 and F2 generations. Ellipses indicate the distribution of samples within each experimental group (F1: n = 6/group; F2: n = 4-5/group for figures B-D). (E) UpSet plot showing the overlap of differentially expressed genes (DEGs; adjusted P < 0.05, |fold change| ≥ 1.5) among F1 (LUN vs. CON) and F2 (LC vs. CC and LL vs. CC) comparisons. Horizontal bars indicate the total number of DEGs per comparison, while vertical bars represent unique and shared DEGs, as defined by the connected dots below. (F) Volcano plots showing differential gene expression in F1 (LUN vs. CON), F2 (LC vs. CC and LL vs. CC). Significantly upregulated (red) and downregulated (green) genes were defined by adjusted P < 0.05 and |log₂FC| ≥ 0.585 (|fold change| ≥ 1.5). Triangles indicate genes with −log₁₀(adjusted P) ≥ 20. Data (A, B, C) are presented as mean ± SEM. Statistical significance was determined using the Mann–Whitney U test (A, C) or two-way ANOVA followed by Šídák’s post hoc test (B);. p < 0.05, **p < 0.01, ***p < 0.001, ****p < 0.0001.

**Fig. S4.**
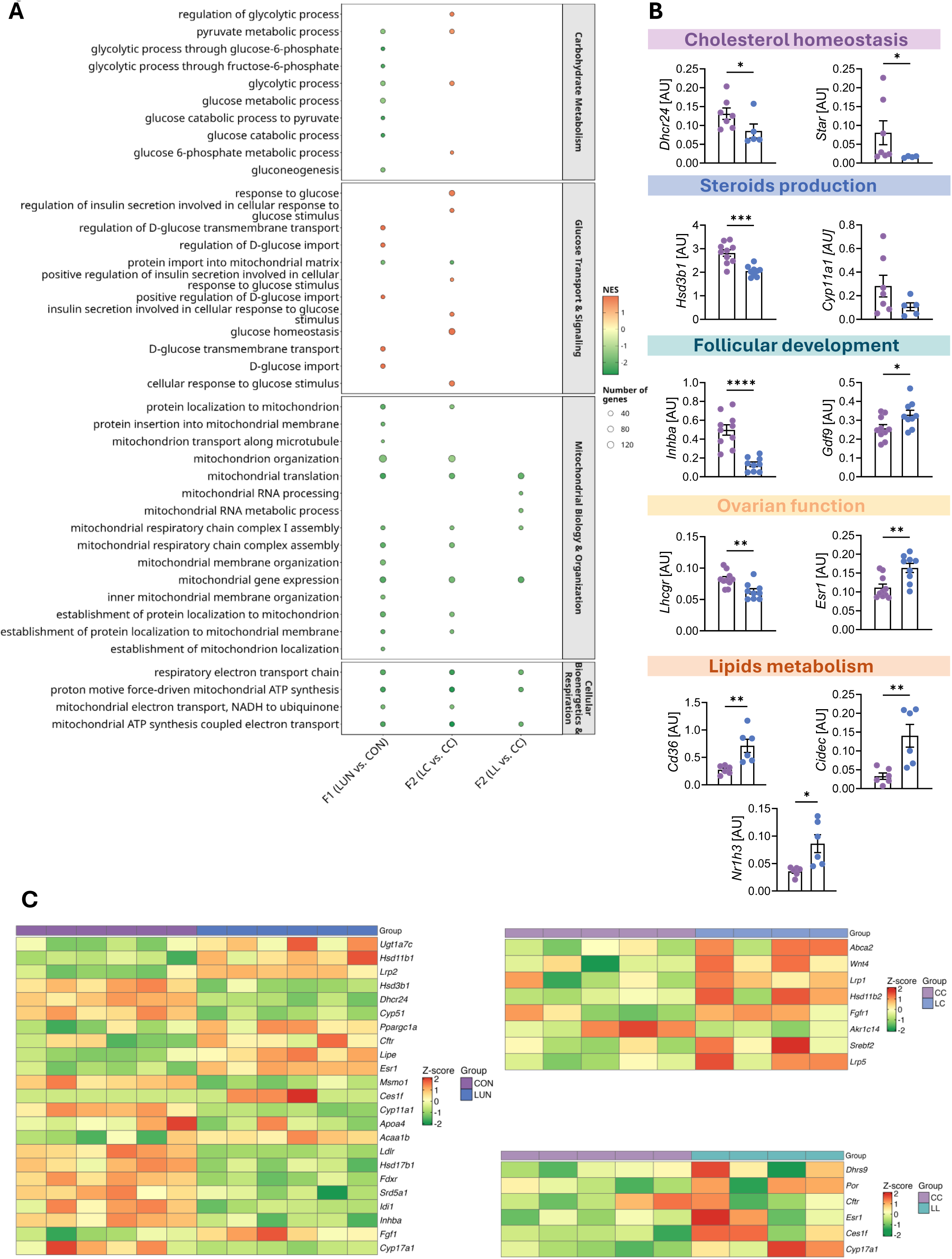
Ovarian transcriptomic remodeling in F1 and F2 female offspring, related to Fig. 3. (A) GSEA of selected GO terms related to glucose metabolism and mitochondrial function in F1 (LUN vs. CON) and F2 (LC vs. CC and LL vs. CC; adjusted P < 0.05). Dot size indicates gene count, and color represents normalized enrichment score (NES; red, positive; green, negative; (F1: n = 6/group; F2: n = 4-5/group). (B) RT-PCR analysis of genes involved in steroidogenesis, ovarian function, follicular development, and lipids metabolism in F1 female ovaries (n = 5-10). (C) Heatmap showing DEGs (adjusted P < 0.05, |log₂FC| ≥ 0.585) associated with steroid, cholesterol, and sterol metabolic processes in F1 (LUN vs. CON) and F2 (LC vs. CC and LL vs. CC). Colors indicate Z-score-normalized gene expression (red, higher; green, lower). Data (B) are presented as mean ± SEM. Statistical significance was determined using the Student’s t-test or the Mann–Whitney U test (D). *p < 0.05, **p < 0.01, ***p < 0.001, ****p < 0.0001.

**Fig. S5.**
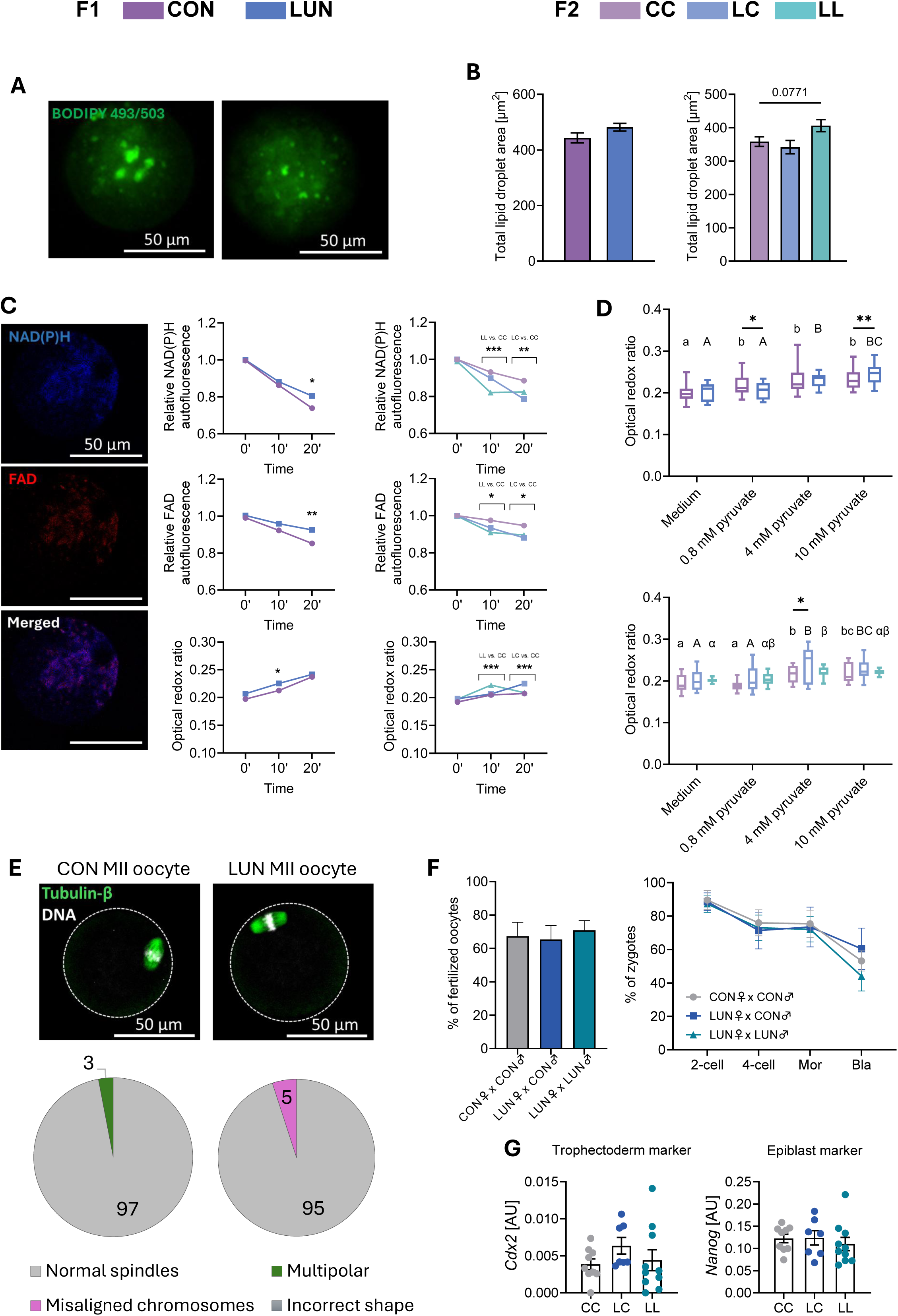
Oocyte lipid droplet organization, redox dynamics, and selected measures of developmental competence, related to Fig. 4 (A) Representative images of MII oocytes stained with BODIPY, showing oocytes with larger (left) and smaller (right) lipid droplets. (B) Total lipid droplet area in MII oocytes from F1 and F2 female offspring (F1: n = 35-54 oocytes/group, 5-6 mice/group; F2: n = 36-47 oocytes/group, 5-8 mice/group). (C) Time-dependent changes in NAD(P)H and FAD autofluorescence and the optical redox ratio (ORR) in MII oocytes from F1 and F2 female offspring (F1: n = 114-150 oocytes/group; 9 mice/group; F2: n = 49-70 oocytes/group; 5-7 mice/group). (D) ORR in metaphase II (MII) oocytes from F1 and F2 female offspring in culture medium alone and in the presence of 0.8, 4, or 10 mM pyruvate (F1: n = 31-43 oocytes/group; 6-8 mice/group; F2: n = 9-22 oocytes/group; 5-7 mice/group). (E) Assessment of meiotic spindle morphology in MII oocytes from F1 female offspring (n = 38-42 oocytes/group; 3 mice/group). (F) Fertilization success of F1 oocytes and subsequent embryonic development of the resulting zygotes (n = 279-357 oocytes/group; 6-9 pairs/group). (G) Expression of genes associated with normal embryonic development in embryos derived from F1 oocytes (n = 7-10 blastocysts/group). Data are presented as mean ± SEM, except for box-and-whisker plots, which show the median (center line), interquartile range (box), and minimum and maximum values (whiskers). Statistical significance was assessed using Student’s t-test or one-way ANOVA followed by Dunnett’s multiple-comparisons test (B); two-way ANOVA followed by Šídák’s or Dunnett’s multiple-comparisons test (C); two-way ANOVA followed by Tukey’s multiple-comparisons test (D); one-way or two-way ANOVA followed by Dunnett’s multiple-comparisons test (F); or the Kruskal–Wallis test (G). *p < 0.05, **p < 0.01, ***p < 0.001.

**Fig. S6.**
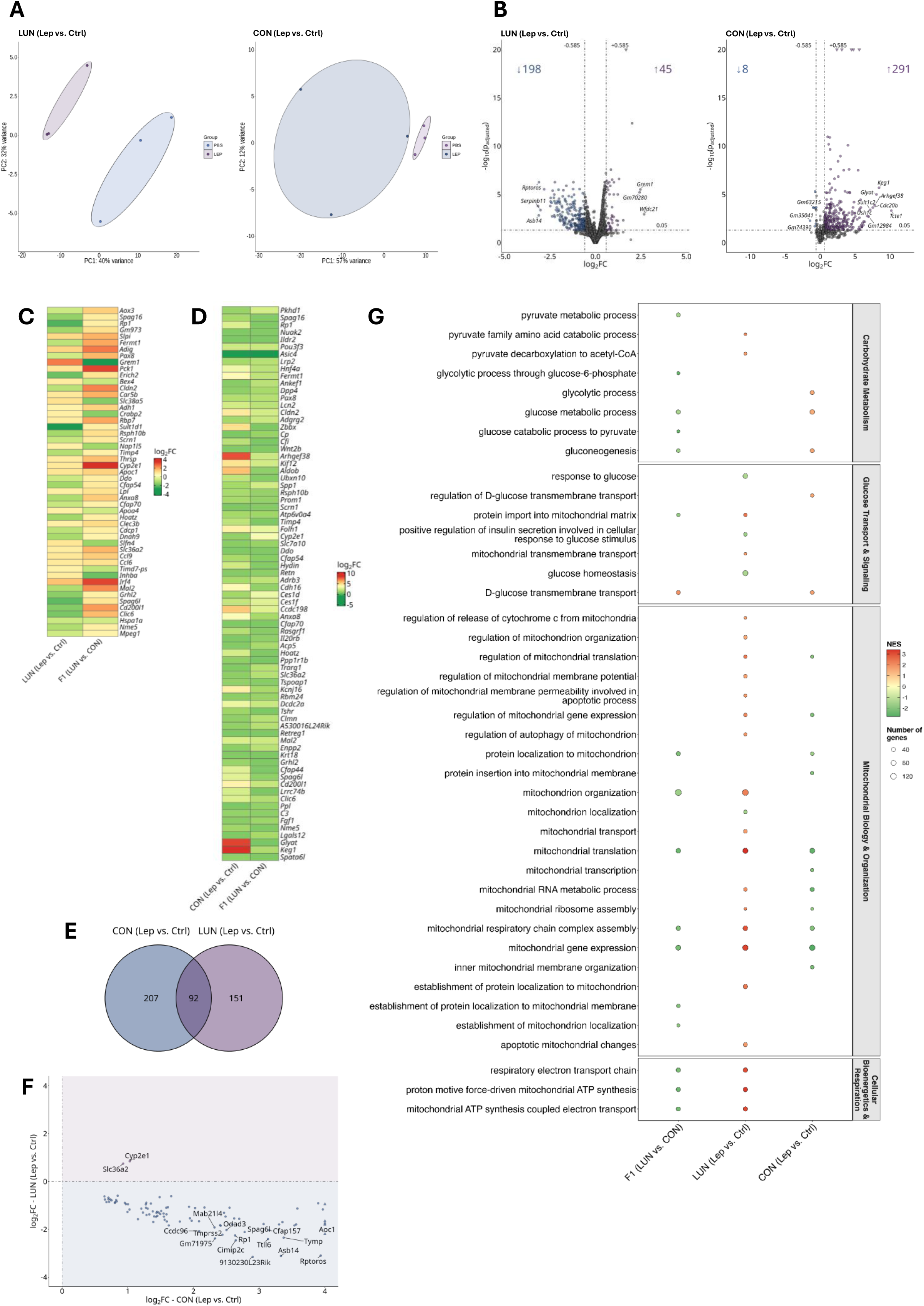
Early-life manipulation of leptin signaling reveals context-dependent ovarian metabolic programming, related to Fig. 5. (A) Principal component analysis (PCA) of gene expression profiles in F1 CON (Lep vs. PBS) and F1 LUN (Lep vs. PBS). Ellipses indicate sample distribution within each group. (B) Volcano plots showing differential gene expression in F1 CON (Lep vs. PBS) and LUN (Lep vs. PBS). Significantly upregulated (red) and downregulated (green) genes were defined by adjusted P < 0.05 and |log₂FC| ≥ 0.585. Triangles indicate genes with −log₁₀(adjusted P) ≥ 20. (C) Heatmap showing the expression patterns of shared DEGs identified in F1 (LUN vs. CON) and F1 LUN (Lep vs. PBS). Colors indicate relative gene expression (red, higher; green, lower). (D) Heatmap showing the expression patterns of shared DEGs identified in F1 (LUN vs. CON) and F1 CON (Lep vs. PBS). Colors indicate relative gene expression (red, higher; green, lower). (E) Venn diagram showing the overlap of DEGs (adjusted P < 0.05, |log₂FC| ≥ 0.585) between F1 CON (Lep vs. PBS) and F1 LUN (Lep vs. PBS) comparisons. (F) Comparison of the expression profile of differentially expressed genes (DEGs; P-adjusted < 0.05 and |log2 fold change| ≥ 0.585) identified in F1 CON (Lep vs. PBS) and F1 LUN (Lep vs. PBS). The x-axis represents the log_2_FC value in F1 CON (Lep vs. PBS), while y-axis in F1 LUN (Lep vs. PBS). (G) GSEA of selected GO terms related to glucose metabolism and mitochondrial function in F1 (LUN vs. CON), F1 CON (Lep vs. PBS), and F1 LUN (Lep vs. PBS) (adjusted P < 0.05). Dot size indicates gene count, and color represents normalized enrichment score (NES; red, positive; green, negative).

**Table S1.** MALDI-TOF/TOF identification of proteins from 2D-DIGE spots, related to Figure 1.

| **Spot ID** | **Gene symbol** | **Protein name** | **GI identifier** | **Protein score** | **Sequence coverage (%)** | **Peptide ion score** | **Peptide sequence** | **Fold change LUN/CON** | **p value (FDR)** |
|---|---|---|---|---|---|---|---|---|---|
| **F0_44** | Cel | bile salt-activated lipase precursor | 6753406 | 260 | 17 | 12<br>41<br>26<br>50<br>27<br>62 | HPGWQGTLK<br>NYLYDGEEIATR<br>GNVIVVTFNYR<br>VGPLGFLSTGDANLPGNFGLR<br>QTVTEEDFYR<br>TYSYLFSHPSR | -2.20 | 0.016 |
| **F0_170** | Trf | serotransferrin precursor | 20330802 | 535 | 29 | 38<br>41<br>64<br>76<br>17<br>66<br>88 | ADRDQYELLCLDNTR<br>DQYELLCLDNTR<br>KPVDQYEDCYLAR<br>LYLGHNYVTAIR<br>NLKQEDFELLCPDGTR<br>QEDFELLCPDGTR<br>DFASCHLAQAPNHVVVSR | -2.55 | 0.036 |
| **F0_172** | Trf | serotransferrin precursor | 20330802 | 961 | 47 | 114<br>67<br>74<br>48<br>40<br>83<br>30<br>82<br>88 | ADRDQYELLCLDNTR<br>DQYELLCLDNTR<br>KPVDQYEDCYLAR<br>SKDFQLFSSPLGK<br>DFQLFSSPLGK<br>LYLGHNYVTAIR<br>NLKQEDFELLCPDGTR<br>QEDFELLCPDGTR<br>DFASCHLAQAPNHVVVSR | -2.68 | 0.030 |
| **F0_173** | Trf | serotransferrin precursor | 20330802 | 703 | 39 | 84<br>61<br>73<br>77<br>53<br>82<br>89<br>34 | ADRDQYELLCLDNTR<br>DQYELLCLDNTR<br>KPVDQYEDCYLAR<br>LYLGHNYVTAIR<br>WCALSHLER<br>QEDFELLCPDGTR<br>DFASCHLAQAPNHVVVSR<br>AVLTSQETLFGGSDCTGNFCLFK | -2.55 | 0.028 |
| **F0_180** | Trf | serotransferrin precursor | 20330802 | 961 | 47 | 114<br>67<br>74<br>48<br>40<br>83<br>30<br>82<br>88 | ADRDQYELLCLDNTR<br>DQYELLCLDNTR<br>KPVDQYEDCYLAR<br>SKDFQLFSSPLGK<br>DFQLFSSPLGK<br>LYLGHNYVTAIR<br>NLKQEDFELLCPDGTR<br>QEDFELLCPDGTR<br>DFASCHLAQAPNHVVVSR | -2.86 | 0.032 |
| **F0_181** | Trf | serotransferrin precursor | 20330802 | 736 | 55 | 121<br>65<br>72<br>44<br>55<br>97<br>35<br>82<br>94 | ADRDQYELLCLDNTR<br>DQYELLCLDNTR<br>KPVDQYEDCYLAR<br>SKDFQLFSSPLGK<br>DFQLFSSPLGK<br>LYLGHNYVTAIR<br>NLKQEDFELLCPDGTR<br>QEDFELLCPDGTR<br>DFASCHLAQAPNHVVVSR | -2.85 | 0.033 |
| **F0_188** | Trf | serotransferrin precursor | 20330802 | 492 | 27 | 81<br>71<br>71<br>16<br>52<br>85 | ADRDQYELLCLDNTR<br>KPVDQYEDCYLAR<br>LYLGHNYVTAIR<br>NLKQEDFELLCPDGTR<br>QEDFELLCPDGTR<br>DFASCHLAQAPNHVVVSR | -2.66 | 0.036 |
| **F0_189** | Trf | serotransferrin precursor | 20330802 | 976 | 48 | 115<br>58<br>78<br>42<br>97<br>57<br>10<br>47<br>76<br>85 | ADRDQYELLCLDNTR<br>DQYELLCLDNTR<br>KPVDQYEDCYLAR<br>SKDFQLFSSPLGK<br>LYLGHNYVTAIR<br>WCALSHLER<br>HQTVLDNTEGKNPAEWAK<br>NLKQEDFELLCPDGTR<br>QEDFELLCPDGTR<br>DFASCHLAQAPNHVVVSR | -2.95 | 0.035 |
| **F0_190** | Trf | serotransferrin precursor | 20330802 | 646 | 33 | 43<br>47<br>64<br>37<br>87<br>28<br>70<br>90 | ADRDQYELLCLDNTR<br>DQYELLCLDNTR<br>KPVDQYEDCYLAR<br>SKDFQLFSSPLGK<br>LYLGHNYVTAIR<br>NLKQEDFELLCPDGTR<br>QEDFELLCPDGTR<br>DFASCHLAQAPNHVVVSR | -2.96 | 0.033 |
| **F0_193** | Trf | serotransferrin precursor | 20330802 | 1020 | 51 | 121<br>65<br>72<br>37<br>55<br>97<br>58<br>30<br>29<br>82<br>85 | ADRDQYELLCLDNTR<br>DQYELLCLDNTR<br>KPVDQYEDCYLAR<br>SKDFQLFSSPLGK<br>DFQLFSSPLGK<br>LYLGHNYVTAIR<br>WCALSHLER<br>IECESAETTEDCIEK<br>NLKQEDFELLCPDGTR<br>QEDFELLCPDGTR<br>DFASCHLAQAPNHVVVSR | -2.83 | 0.032 |
| **F0_196** | Trf | serotransferrin precursor | 20330802 | 833 | 36 | 111<br>55<br>82<br>121<br>95<br>23<br>71<br>126 | ADRDQYELLCLDNTR<br>DQYELLCLDNTR<br>KPVDQYEDCYLAR<br>LYLGHNYVTAIR<br>FDEFFSQGCAPGYEK<br>NLKQEDFELLCPDGTR<br>QEDFELLCPDGTR<br>DFASCHLAQAPNHVVVSR | -3.16 | 0.036 |
| **F0_199** | Trf | unnamed protein product | 74178118 | 389 | 17 | 46<br>51<br>60<br>64<br>56 | ADRDQYELLCLDNTR<br>KPVDQYEDCYLAR<br>LYLGHNYVTAIR<br>QEDFELLCPDGTR<br>DFASCHLAQAPNHVVVSR | -2.74 | 0.035 |
| **F0_203** | Trf | serotransferrin precursor | 20330802 | 724 | 43 | 107<br>47<br>72<br>84<br>36<br>40<br>77<br>88 | ADRDQYELLCLDNTR<br>DQYELLCLDNTR<br>KPVDQYEDCYLAR<br>LYLGHNYVTAIR<br>FDEFFSQGCAPGYEK<br>NLKQEDFELLCPDGTR<br>QEDFELLCPDGTR<br>DFASCHLAQAPNHVVVSR | -2.85 | 0.036 |
| **F0_209** | Trf | serotransferrin precursor | 20330802 | 961 | 47 | 114<br>67<br>74<br>48<br>40<br>83<br>30<br>82<br>88 | ADRDQYELLCLDNTR<br>DQYELLCLDNTR<br>KPVDQYEDCYLAR<br>SKDFQLFSSPLGK<br>DFQLFSSPLGK<br>LYLGHNYVTAIR<br>NLKQEDFELLCPDGTR<br>QEDFELLCPDGTR<br>DFASCHLAQAPNHVVVSR | -2.97 | 0.031 |
| **F0_223** | Alb | albumin preproprotein | 163310765 | 1180 | 52 | 77<br>117<br>134<br>28<br>64<br>57<br>107<br>86<br>71<br>167 | YNDLGEQHFK<br>LSQTFPNADFAEITK<br>ECCHGDLLECADDR<br>ECCHGDLLECADDRAELAK<br>DVFLGTFLYEYSR<br>RHPDYSVSLLLR<br>LGEYGFQNAILVR<br>APQVSTPTLVEAAR<br>RPCFSALTVDETYVPK<br>AADKDTCFSTEGPNLVTR | -2.46 | 0.0012 |
| **F0_225** | Trf | serotransferrin precursor | 20330802 | 594 | 34 | 48<br>56<br>72<br>65<br>40<br>67<br>86 | ADRDQYELLCLDNTR<br>DQYELLCLDNTR<br>KPVDQYEDCYLAR<br>LYLGHNYVTAIR<br>WCALSHLER<br>QEDFELLCPDGTR<br>DFASCHLAQAPNHVVVSR | -2.36 | 0.026 |
| **F0_233** | Trf | serotransferrin precursor | 20330802 | 735 | 44 | 108<br>50<br>79<br>86<br>55<br>80<br>110 | ADRDQYELLCLDNTR<br>DQYELLCLDNTR<br>KPVDQYEDCYLAR<br>LYLGHNYVTAIR<br>FDEFFSQGCAPGYEK<br>QEDFELLCPDGTR<br>DFASCHLAQAPNHVVVSR | -3.18 | 0.033 |
| **F0_287** | Cel | bile salt-activated lipase precursor | 6753406 | 318 | 12 | 52<br>48<br>117<br>71 | NYLYDGEEIATR<br>GNVIVVTFNYR<br>VGPLGFLSTGDANLPGNFGLR<br>TYSYLFSHPSR | -2.35 | 0.026 |
| **F0_300** | gag | gag | 1245742 | 379 | 14 | 98<br>43<br>89<br>89 | DPPAADSTSSQAFPLR<br>NHLVLYR<br>QLLLAGLQNAGR<br>GITQGPNESPSAFLER | 1.93 | 0.045 |
| **F0_573** | Csn1s1 | casein alpha, isoform CRA_b, partial | 148668912 | 423 | 29 | 149<br>84<br>70<br>18<br>79 | NIANEDMLNQCTLEQLQR<br>LSQSYYPHMEQPYR<br>MNAYSQVQMR<br>MNAYSQVQMR (Oxidation M)<br>AVLNTFKPIVSK | 1.64 | 0.0011 |
| **F0_584** | Csn1s1 | casein alpha, isoform CRA_b, partial | 148668912 | 440 | 30 | 34<br>139<br>71<br>81<br>47<br>57 | ALLTEQNDEIK<br>NIANEDMLNQCTLEQLQR<br>LSQSYYPHMEQPYR<br>MNAYSQVQMR<br>MNAYSQVQMR (Oxidation M)<br>AVLNTFKPIVSK | -1.29 | 0.041 |
| **F0_600** | Csn1s1 | casein alpha, isoform CRA_b, partial | 148668912 | 355 | 29 | 117<br>61<br>56<br>11<br>73 | NIANEDMLNQCTLEQLQR<br>LSQSYYPHMEQPYR<br>MNAYSQVQMR<br>MNAYSQVQMR (Oxidation M)<br>AVLNTFKPIVSK | 1.52 | 0.023 |
| **F0_602** | Csn1s1 | alpha-S1-casein isoform c precursor | 553727030 | 450 | 29 | 88<br>146<br>78<br>80<br>42 | NAVSSQTQQQHSSSEEIFK<br>NIANEDMLNQCTLEQLQR<br>LSQSYYPHMEQPYR<br>MNAYSQVQMR<br>MNAYSQVQMR (Oxidation M) | 1.70 | 0.00046 |
| **F0_612** | Csn1s1 | casein alpha, isoform CRA_b, partial | 148668912 | 336 | 25 | 144<br>74<br>81<br>63 | NIANEDMLNQCTLEQLQR<br>LSQSYYPHMEQPYR<br>MNAYSQVQMR<br>MNAYSQVQMR (Oxidation M) | 1.30 | 0.045 |
| **F0_614** | Csn1s1 | casein alpha, isoform CRA_b, partial | 148668912 | 271 | 31 | 42<br>24<br>41<br>21<br>33<br>75 | YLNLNQEFVNNMNR (Oxidation M)<br>ALLTEQNDEIK<br>NIANEDMLNQCTLEQLQR (Oxidation M)<br>YNQLLQK<br>LSQSYYPHMEQPYR (Oxidation M)<br>AVLNTFKPIVSK | 1.51 | 0.0062 |
| **F0_620** | Csn1s1 | alpha-S1-casein isoform c precursor | 553727030 | 427 | 33 | 36<br>123<br>69<br>67<br>42<br>69 | NAVSSQTQQQHSSSEEIFK<br>NIANEDMLNQCTLEQLQR<br>LSQSYYPHMEQPYR<br>MNAYSQVQMR<br>MNAYSQVQMR (Oxidation M)<br>AVLNTFKPIVSK | 1.80 | 0.0033 |
| **F0_626** | Csn1s1 | alpha-S1-casein isoform c precursor | 553727030 | 425 | 33 | 141<br>76<br>67<br>12<br>91 | NIANEDMLNQCTLEQLQR<br>LSQSYYPHMEQPYR<br>MNAYSQVQMR<br>MNAYSQVQMR (Oxidation M)<br>AVLNTFKPIVSK | 1.94 | 0.0022 |
| **F0_634** | Csn1s1 | alpha-S1-casein isoform c precursor | 553727030 | 196 | 29 | 55<br>45<br>56<br>7 | NAVSSQTQQQHSSSEEIFK<br>LSQSYYPHMEQPYR<br>MNAYSQVQMR<br>MNAYSQVQMR (Oxidation M) | 1.92 | 0.0021 |
| **F0_643** | Csn1s1 | alpha-S1-casein isoform c precursor | 553727030 | 152 | 29 | 54<br>47 | YLNLNQEFVNNMNR (Oxidation M)<br>LSQSYYPHMEQPYR (Oxidation M) | 1.90 | 0.0011 |
| **F0_648** | Csn1s1 | alpha-S1-casein isoform c precursor | 553727030 | 426 | 29 | 62<br>118<br>48<br>70<br>12<br>68 | NAVSSQTQQQHSSSEEIFK<br>NIANEDMLNQCTLEQLQR<br>LSQSYYPHMEQPYR<br>MNAYSQVQMR<br>MNAYSQVQMR (Oxidation M)<br>AVLNTFKPIVSK | 1.90 | 0.0051 |
| **F0_705** | Csn1s1 | casein alpha, isoform CRA_b, partial | 148668912 | 436 | 19 | 153<br>94<br>68<br>32<br>93 | NIANEDMLNQCTLEQLQR<br>LSQSYYPHMEQPYR<br>MNAYSQVQMR<br>MNAYSQVQMR (Oxidation M)<br>AVLNTFKPIVSK | -1.85 | 0.034 |
| **F0_862** | Csn2 | beta-casein isoform e precursor | 553727100 | 189 | 13 | 132<br>75<br>46 | VNLMGQLQAEDVLQAK<br>VNLMGQLQAEDVLQAK (Oxidation M)<br>QMPLLNSETVLR (Oxidation M) | 1.91 | 0.0024 |
| **F0_863** | Csn2 | beta-casein isoform d precursor | 553727062 | 189 | 18 | 138<br>36 | VNLMGQLQAEDVLQAK<br>QMPLLNSETVLR (Oxidation M) | 1.70 | 8.6e-005 |
| **F0_871** | Csn2 | beta-casein isoform e precursor | 553727100 | 216 | 24 | 133<br>80<br>25<br>60 | VNLMGQLQAEDVLQAK<br>VNLMGQLQAEDVLQAK (Oxidation M)<br>QMPLLNSETVLR<br>QMPLLNSETVLR (Oxidation M) | 2.00 | 0.00027 |
| **F0_886** | Csn2 | beta-casein isoform e precursor | 553727100 | 194 | 13 | 131<br>47 | VNLMGQLQAEDVLQAK<br>QMPLLNSETVLR (Oxidation M) | 1.68 | 0.00077 |
| **F0_892** | Csn2 | beta-casein isoform e precursor | 553727100 | 79 | 13 | 84<br>63 | VNLMGQLQAEDVLQAK<br>QMPLLNSETVLR (Oxidation M) | 1.92 | 0.00071 |
| **F0_900** | Csn2 | beta-casein isoform e precursor | 553727100 | 197 | 13 | 132<br>48 | VNLMGQLQAEDVLQAK<br>QMPLLNSETVLR (Oxidation M) | 1.66 | 0.00082 |
| **F0_1090** | Csn1s2a | alpha-S2-casein-like A isoform 4 precursor | 756141027 | 325 | 40 | 69<br>116<br>84 | LDNSVFFQTTK<br>YIQYQQVTIPQLPQALHPQIPVSYWYPSK<br>DYTFPNAHYTR | -1.25 | 0.030 |
| **F0_1097** | Csn1s2a | alpha-S2-casein-like A isoform 4 precursor | 756141027 | 94 | 38 | 35<br>30 | YIQYQQVTIPQLPQALHPQIPVSYWYPSK<br>LDNSVFFQTTK | 1.56 | 0.031 |
| **F0_1104** | Csn1s2a | alpha-S2-casein-like A isoform 4 precursor | 756141027 | 273 | 36 | 33<br>113<br>86 | LDNSVFFQTTK<br>YIQYQQVTIPQLPQALHPQIPVSYWYPSK<br>DYTFPNAHYTR | -1.45 | 0.0044 |
| **F0_1121** | Csn1s2a | alpha-S2-casein-like A isoform 5 precursor | 756141025 | 279 | 31 | 6<br>92<br>70<br>74 | SKLDNSVFFQTTK<br>LDNSVFFQTTK<br>YIQYQQVTIPQLPQALHPQIPVSYWYPSK<br>DYTFPNAHYTR | 1.67 | 0.012 |
| **F0_1160** | Csn1s2a | alpha-S2-casein-like A isoform 4 precursor | 756141027 | 119 | 36 | 65<br>36 | YIQYQQVTIPQLPQALHPQIPVSYWYPSK<br>LDNSVFFQTTK | -1.49 | 0.040 |
| **F0_1161** | Csn1s2a | alpha-S2-casein-like A isoform 4 precursor | 756141027 | 294 | 36 | 55<br>122<br>76 | LDNSVFFQTTK<br>YIQYQQVTIPQLPQALHPQIPVSYWYPSK<br>DYTFPNAHYTR | -1.53 | 0.012 |
| **F0_1165** | Csn1s2a | alpha-S2-casein-like A isoform 5 precursor | 756141025 | 148 | 30 | 118<br>48 | YIQYQQVTIPQLPQALHPQIPVSYWYPSK<br>LDNSVFFQTTK | -1.40 | 0.050 |
| **F0_1169** | Trf | Transferrin | AAL3445331 | 498 | 26 | 36<br>45<br>71<br>65<br>32<br>59<br>62<br>31 | ADRDQYELLCLDNTR<br>DQYELLCLDNTR<br>KPVDQYEDCYLAR<br>LYLGHNYVTAIR<br>WCALSHLER<br>QEDFELLCPDGTR<br>DFASCHLAQAPNHVVVSR<br>YLGAEYMQSVGNMR | 1.91 | 0.00054 |
| **F0_1251** | Csn1s2b | alpha-S2-casein-like B isoform 2 precursor | 671744842 | 138 | 28 | 86<br>32 | VSDIISQQQYNQK<br>LLHQYQK | 1.59 | 0.0044 |
| **F0_1256** | Csn1s2b | alpha-S2-casein-like B isoform 3 precursor | 671744844 | 193 | 42 | 80<br>37<br>33 | VSDIISQQQYNQK<br>ITWPQFVK<br>LLHQYQK | 1.76 | 0.018 |
| **F0_1270** | Csn1s2b | alpha-S2-casein-like B isoform 3 precursor | 671744844 | 136 | 15 | 80<br>38 | VSDIISQQQYNQK<br>LLHQYQK | 1.47 | 0.0068 |
| **F0_1304** | Lalba | Chain C, Alpha-lactalbumin | 93279806 | 160 | 34 | 55<br>32<br>16<br>29 | SSEFPESENICGISCDK<br>LLDDELDDDIACAK<br>GIDYWK<br>LEQWR | -4.61 | 0.0040 |
| **F0_1308** | Lalba | Chain C, Alpha-lactalbumin | 93279806 | 194 | 34 | 68<br>46<br>16<br>29 | SSEFPESENICGISCDK<br>LLDDELDDDIACAK<br>GIDYWK<br>LEQWR | -4.39 | 0.0053 |
| **F0_1321** | Wap | whey acidic protein precursor | 93204854 | 161 | 26 | 117<br>11 | AGFCPWNLLQMISSTGPCPMK<br>IECSSDR | -1.84 | 0.026 |
| **F0_1335** | B2m | B(2)-microglobulin | 74142154 | 91 | 14 | 46<br>30 | TPQIQVYSR<br>TVYWDRDM | 2.35 | 0.00020 |
| **F0_1418** | Csn1s1 | Csn1s1 protein | 12805273 | 325 | 29 | 141<br>80<br>65<br>31 | NIANEDMLNQCTLEQLQR<br>LSQSYYPHMEQPYR<br>MNAYSQVQMR<br>MNAYSQVQMR (Oxidation M) | 1.34 | 0.018 |
| **F0_1421** | Csn1s1 | casein alpha, isoform CRA_b, partial | 148668912 | 524 | 29 | 49<br>161<br>94<br>76<br>18<br>101 | ALLTEQNDEIK<br>NIANEDMLNQCTLEQLQR<br>LSQSYYPHMEQPYR<br>MNAYSQVQMR<br>MNAYSQVQMR (Oxidation M)<br>AVLNTFKPIVSK | 1.34 | 0.0086 |
| **F1_223** | Trf | serotransferrin precursor | 20330802 | 1170 | 55 | 110<br>70<br>91<br>102<br>64<br>89<br>148<br>120<br>62 | ADRDQYELLCLDNTR<br>KPVDQYEDCYLAR<br>SKDFQLFSSPLGK<br>LYLGHNYVTAIR<br>WCALSHLER<br>FDEFFSQGCAPGYEK<br>HQTVLDNTEGKNPAEWAK<br>NLKQEDFELLCPDGTR<br>LLEACTFHKH | 1.48 | 0.026 |
| **F1_325** | Qsox1 | sulfhydryl oxidase 1 isoform b precursor | 12963609 | 886 | 44 | 87<br>12<br>68<br>36<br>47<br>29<br>11<br>63<br>124<br>59<br>98<br>56 | EFNIAGFPTVR<br>LIDALESHRDTWPPACPPLEPAK<br>LNDIDGFFTR<br>NKADYLALVFER<br>SFYTSYLR<br>FSVLEGQR<br>RIPYSFFK<br>VNWVGCQGSEPHFR<br>YSEAHPQEPADGQEVLQAMR<br>SYVQFFFGCR<br>DCADHFEQMAAASMHQVR<br>SPSNAILWLWTSHNR | 1.33 | 0.00037 |
| **F1_340** | Kng1 | kininogen-1 isoform 4 precursor | 2601493074 | 306 | 35 | 38<br>11<br>103<br>44<br>9 | SGNQYMLHR<br>SGNQYMLHR (Oxidation M)<br>ENEFFIVTQTCK<br>YVIEFIAR<br>AGAEPAPER | 1.18 | 0.027 |
| **F1_346** | Kng1 | kininogen-1 isoform 2 precursor | 12963497 | 255 | 23 | 67<br>93<br>42 | TDGSPTFYSFK<br>ENEFFIVTQTCK<br>YVIEFIAR | 1.24 | 0.039 |
| **F1_439** | Ahsg | alpha-2-HS-glycoprotein isoform 1 precursor | 7304875 | 588 | 33 | 115<br>26<br>15<br>110<br>29<br>149<br>53<br>43 | QLTEHAVEGDCDFHILK<br>QDGQFR<br>LVEISR<br>ANLMHNLGGEEVSVACK<br>TYHDLR<br>HAFSPVASVESASGETLHSPK<br>VGQPGAAGPVSPMCPGR<br>VGQPGAAGPVSPMCPGR (Oxidation M) | 1.19 | 0.027 |
| **F1_763** | Csn1s1 | Csn1s1 protein | 12805273 | 459 | 31 | 156<br>81<br>65<br>49<br>112 | NIANEDMLNQCTLEQLQR<br>LSQSYYPHMEQPYR<br>MNAYSQVQMR<br>MNAYSQVQMR (Oxidation M)<br>AVLNTFKPIVSK | 1.28 | 0.033 |
| **F1_988** | Csn2 | Beta-casein | 553727100 | 65 | 19 | 32<br>30 | HKQMPLLNSETVLR (Oxidation M)<br>QMPLLNSETVLR (Oxidation M) | -1.11 | 0.024 |
| **F1_1486** | Hbb-b1 | Chain D, hemoglobin beta-single chain | 18655689 | 160 | 41 | 10<br>41<br>13<br>27<br>17 | VNADEVGGEALGR<br>LLVVYPWTQR<br>VITAFNDGLNHLDSLK<br>LHVDPENFR<br>DFTPAAQAAFQK | -4.49 | 0.030 |
| **F1_1517** | Csn1s1 | casein alpha, isoform CRA_b, partial | 148668912 | 316 | 20 | 139<br>83<br>69<br>38 | NIANEDMLNQCTLEQLQR<br>LSQSYYPHMEQPYR<br>MNAYSQVQMR<br>MNAYSQVQMR (Oxidation M) | 1.40 | 0.024 |
| **F1_1520** | IGHA | TPA: IGHA*09, partial | 2562371585 | 124 | 28 | 64<br>30 | NPTIYPLTLPR<br>AVQNSCGCYSVSSVLPGCAER | 2.07 | 0.031 |

Table legend:
Protein identities were assigned by Mascot database searching. F0 and F1 denote the generations analyzed in the first and second 2D-DIGE experiments, respectively. Numbers following the F0 or F1 prefix indicate spot identifiers. Only peptide matches with a reported ion score are listed.

**Table S2.** CyDye labeling scheme for the F0 and F1 2D-DIGE experiments.

| **Experiment** | **Gel no.** | **Cy2** | **Cy3** | **Cy5** |
|---|---|---|---|---|
| F0 | 1 | F0 pooled standard | CON18 | LUN14 |
| F0 | 2 | F0 pooled standard | CON17 | LUN15 |
| F0 | 3 | F0 pooled standard | LUN16 | CON11 |
| F1 | 1 | F1 pooled standard | CON2 | LUN9 |
| F1 | 2 | F1 pooled standard | CON4 | LUN10 |
| F1 | 3 | F1 pooled standard | LUN14 | CON8 |
| F1 | 4 | F1 pooled standard | LUN17 | CON12 |

Each sample represents milk from an individual dam. Separate Cy2-labeled internal standards were prepared by pooling equal amounts of protein from all samples within each experiment (F0, six samples; F1, eight samples).

**Table S3.**
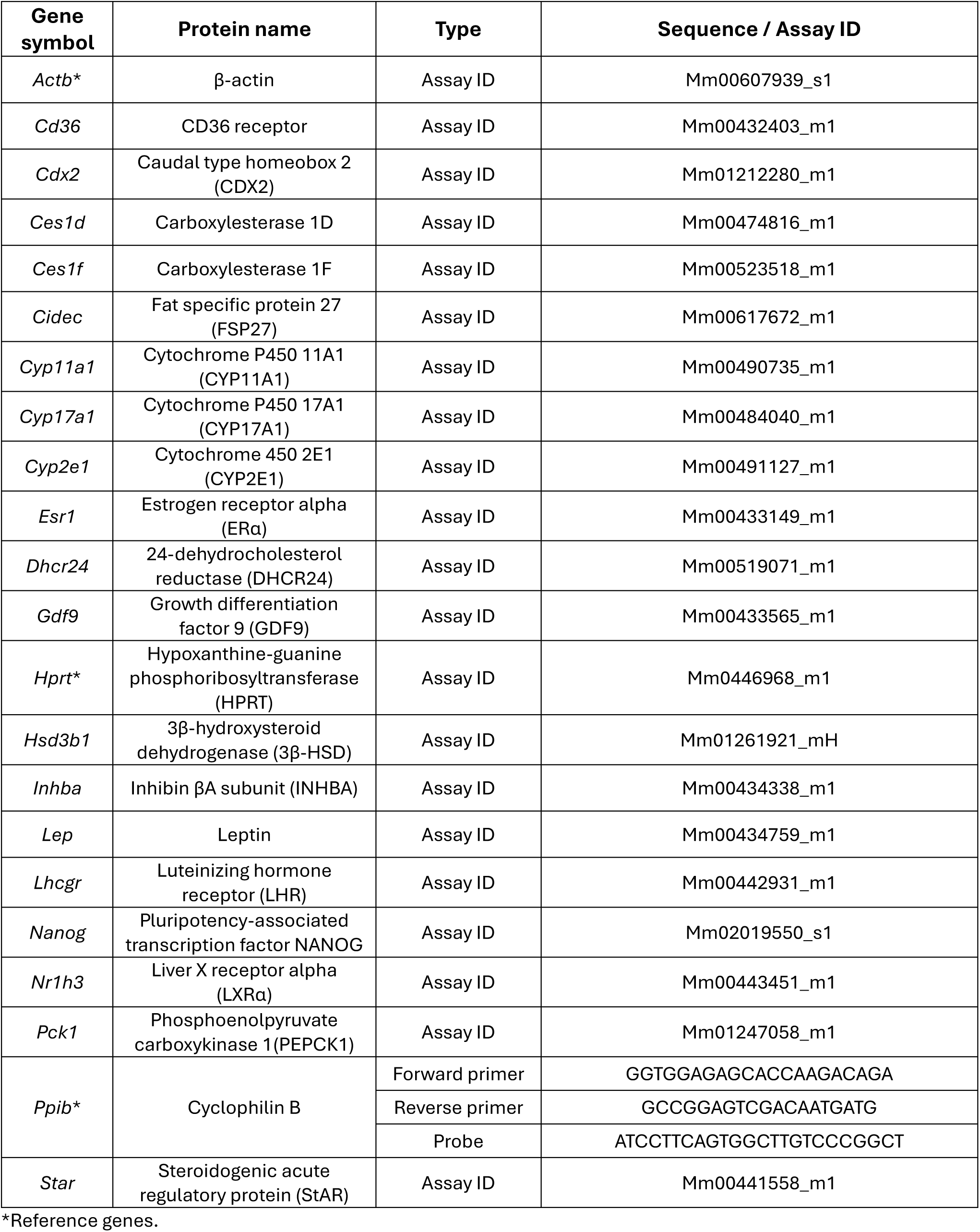
TaqMan Gene Expression Assays used for Real-time PCR.

